# White Matter Tracts of All Great Apes Reveal Remodeling of Ancestral Circuits for Human Language

**DOI:** 10.64898/2026.12.15.774118

**Authors:** Yannick Becker, Gereon Ohagen, Cédric Girard-Buttoz, Cornelius Eichner, Michael Paquette, Christian Bock, Carsten Jäger, Tobias Gräßle, EBC Consortium, Philipp Gunz, Roman M. Wittig, Catherine Crockford, Simon E. Fisher, Angela D. Friederici, Alfred Anwander

## Abstract

As brain tissue does not fossilize, human cognitive network evolution must be inferred from living species. We recently found the middle-temporal connection of the arcuate fasciculus, the major human language pathway, in chimpanzees, but two species cannot distinguish continuity from convergence. Using ultra-high-resolution diffusion MRI tractography in all great ape genera, we also found it in gorillas and orangutans, whose lineages diverged before the human-chimpanzee split, indicating continuity. This middle-temporal branch, which in humans links inferior frontal regions for hierarchical structure building with lexical-semantic regions, was strongest in humans and intermediate in bonobos, and its leftward asymmetry was not human-specific. The auditory-motor superior-temporal branch remained stable across species. Language builds on strengthening an ancestral pathway, shifting questions from when it appeared to why it strengthened.

## Introduction

How did human neural circuits evolve structurally to support hallmarks such as language and abstract cognition? One possibility is the evolutionary innovation of new brain structures and their connections. Another is that ancestral structures are remodeled and specialized in each species, through evolutionary selective pressures (*1*, *2*). Classic examples of this general principle of evolutionary biology include the diversification of the tetrapod forelimb into hands, wings, and flippers.

Unlike skeletal anatomy, neural circuits do not leave fossil records. Their evolutionary history must therefore be inferred from the brains of living species. Complete phylogenetic sampling of white matter connectivity across all extant great ape genera has not yet been performed, but provides a unique window into this evolutionary history, because we share with each genus a common ancestor, and together they allow inferences about ancestral neural architectures. Such reconstructions help distinguish evolutionary novelty from the remodeling of pre-existing structures and, once this distinction is made, determine whether novel or remodeled traits shared between lineages were inherited from a common ancestor or arose independently through convergent evolution.

Here we apply this approach to the human dorsal white matter language pathway, the arcuate fasciculus (AF). It links frontal and posterior temporal language areas (*3*), and its organization in humans has long been interpreted as an evolutionary novelty, making it a critical test of the remodeling principle. In humans, similar to functional activation in core language regions (*3*), this structural pathway is typically left-lateralized in the population (*4*, *5*) and exhibits two major temporal terminations: one in the superior temporal gyrus (STG) and one in the middle temporal gyrus (MTG) (*6*). The STG connection is associated with auditory-motor processing and multimodal, intentional communication in both humans and non-human primates (*7–10*), whereas the strongly left-lateralized MTG connection is related to lexical-semantic and syntactic mapping in humans (*3*, *6*, *8*, *11*). The MTG connection and its leftward lateralization were long considered uniquely human and therefore interpreted as evolutionary innovations (for a review: *12*). Indeed, comparative studies in non-human primates described an AF tract that primarily connects the STG and lacks left lateralization (e.g., *13*–*16*), supporting the hypothesis that the human MTG connection evolved as a novel structural pathway related to language.

Building on pioneering comparative tractography in humans and chimpanzees (*17*) and in humans, chimpanzees, and one gorilla (*14*), we recently challenged this view. Using ultra-high-resolution postmortem diffusion MRI, we demonstrated a weak, left-lateralized MTG connection in both captive and wild chimpanzees, showing that the MTG connection did not evolve *de novo* in the human lineage (*18*). This finding, however, created an evolutionary conundrum: a pathway shared by humans and chimpanzees is equally compatible with 1) inheritance from their last common ancestor, producing homologies, and with 2) independent convergent evolution in each lineage after their divergence, producing analogies, driven by similar evolutionary pressures after their divergence (*19*). If the connection evolved recently, it should be absent in gorillas and orangutans; if it is ancestral, it should be present in all great apes. The answer determines whether the neural basis of language required a structural innovation or a change in the weighting of existing connections.

Answering this conundrum requires comparing all great ape genera. Every great ape species has followed a unique evolutionary trajectory over millions of years, shaped by distinct ecological and social environments, resulting in species-specific *Umwelten,* that is, perceptual and behavioral worlds (*20*, *21*) and distinct behaviors and cognitive capacities (e.g., *22*, *23*). Including lineages that diverged before the split between *Homo* and *Pan* (chimpanzees, *Pan troglodytes, and* bonobos, *Pan paniscus*), namely gorillas (*Gorilla* spp.) and orangutans (*Pongo* spp.), makes it possible to distinguish inherited from convergently evolved traits. Including bonobos, the chimpanzee’s sister species, shows whether a phenotype is shared across *Pan* or specific to chimpanzees. This is particularly relevant because chimpanzees and bonobos, although they diverged only about two million years ago (*24*, *25*), differ substantially in their social behavior, including sex-specific hierarchies and bonobo-specific cooperation, such as food sharing, with out-groups (*26*, *27*). The neural underpinnings of these differences remain largely unknown (*28*).

The unique sample assembled in the Evolution of Brain Connectivity (EBC) project (*29*), comprising all extant great ape genera (humans, *Homo sapiens;* bonobos, *Pan paniscus;* chimpanzees, *Pan troglodytes;* gorillas, *Gorilla gorilla;* orangutans, *Pongo abelii* and *Pongo pygmaeus*), allowed us to extend our previous human-chimpanzee comparison to the full great ape lineage. From the non-human great apes, we acquired postmortem diffusion MRI data for tractography at 500 μm isotropic resolution, a voxel volume which is at least 46 times more detailed than in previous in vivo datasets (e.g. *10*, *14*, *17*). We compared the relative weighting (MTG/STG ratio), strength, and lateralization of the MTG and STG connections across species based on the respective streamline counts as measure for white matter connectivity. This allowed us to infer the ancestral neural phenotype of the dorsal pathway and the evolutionary trajectory. We then tested two competing evolutionary hypotheses: whether shared traits were inherited and remodeled from a common ancestor (homology) (i) or arose independently through convergent evolution (analogy) (ii) (Fig. 1).

**Figure 1.**
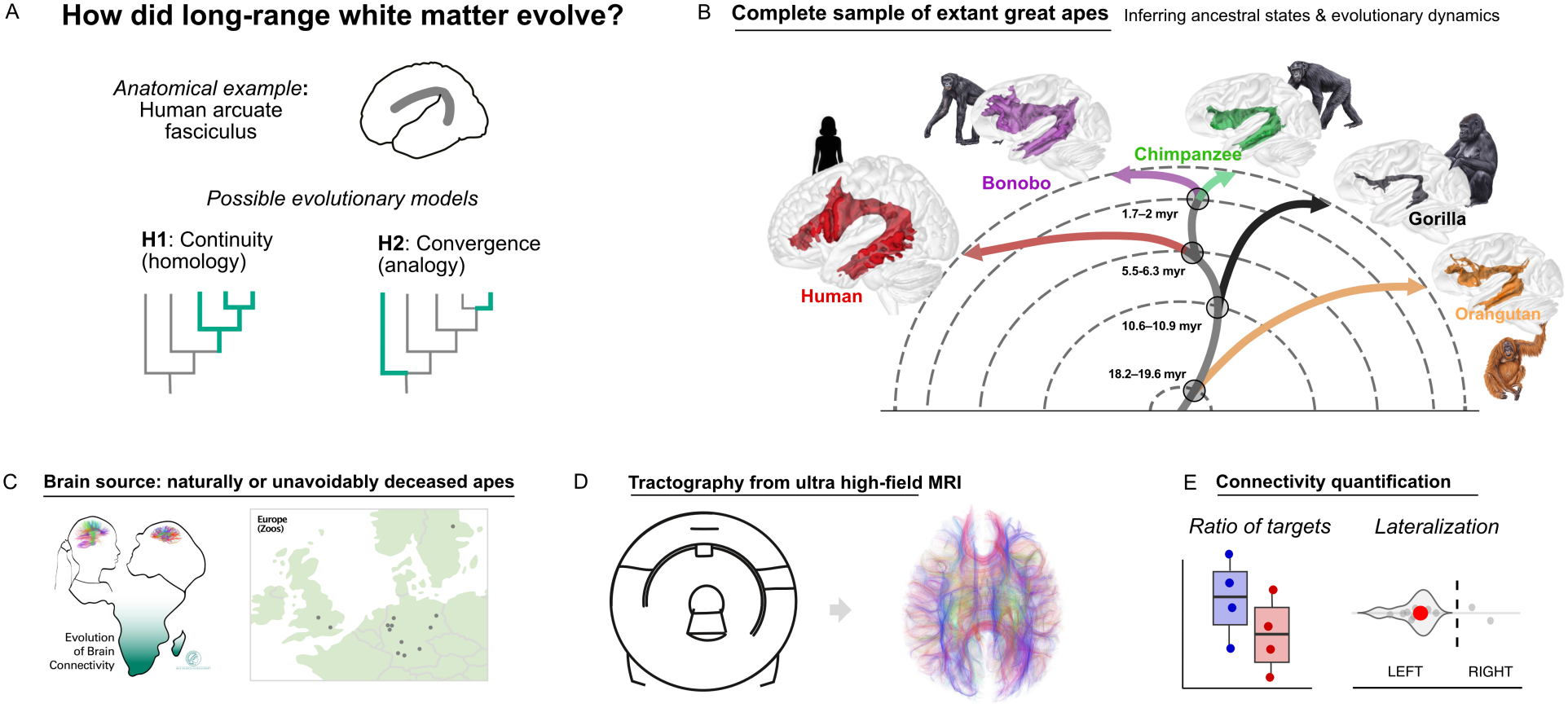
Complete phylogenetic sampling reveals a shared white matter tract for human language across extant great ape genera. **(A)** Two competing evolutionary models for the origin of the human MTG connection of the arcuate fasciculus (AF). Under the continuity hypothesis (H1), the connection was present in the last common ancestor of extant great apes, inherited by all descendant lineages, and subsequently remodeled in strength. Under the convergence hypothesis (H2), it arose independently in separate lineages after their divergence. Green branches indicate lineages carrying the MTG connection. **(B)** Phylogenetic tree of great apes with the group-mean AF-MTG pathway for each species (left hemisphere). Tractography showed MTG connections in all individuals (n=27). Visualization thresholds were identical for all non-human great apes and a higher threshold for humans for clearer visualization. The evolutionary divergence times from the last common ancestor (in millions of years) are marked by dashed lines, and species lineages are indicated by color-coded arrows. **(C)** Brain sourcing network. **(D)** Methodological approach. **(E)** Quantification of the relative strength and lateralization of the AF temporal targets. Great ape illustrations: © Lynx Nature Books.

## Results

### Shared superior and middle temporal connection (STG/MTG) of the arcuate fasciculus (AF) across great apes

The MTG connection, previously described in humans and chimpanzees, was also present in bonobos, gorillas, and orangutans. This was shown by ultra-high-resolution postmortem diffusion MRI of 19 non-human great ape brains and in vivo data from 8 humans. Probabilistic tractography identified AF connections to both the STG and the MTG in every individual across all extant great ape genera. Thus, every analyzed hemisphere showed both connections. The group-mean tractograms revealed a similar shape of the STG and MTG connections across species, whereas the connectivity strength varied (Fig. 2, see Figs. S3 and S4 for individual data). Descriptively, the strength of the STG (blue) and the MTG (red) connections, represented as individual data points, showed a markedly different relationship across species (Fig. 2, lines connecting the medians; note that the logarithmic scale shows relative rather than absolute variability). This qualitative pattern gave rise to quantitative analyses of the relative STG and MTG connectivity (ratio) and the lateralization described below.

**Figure 2.**
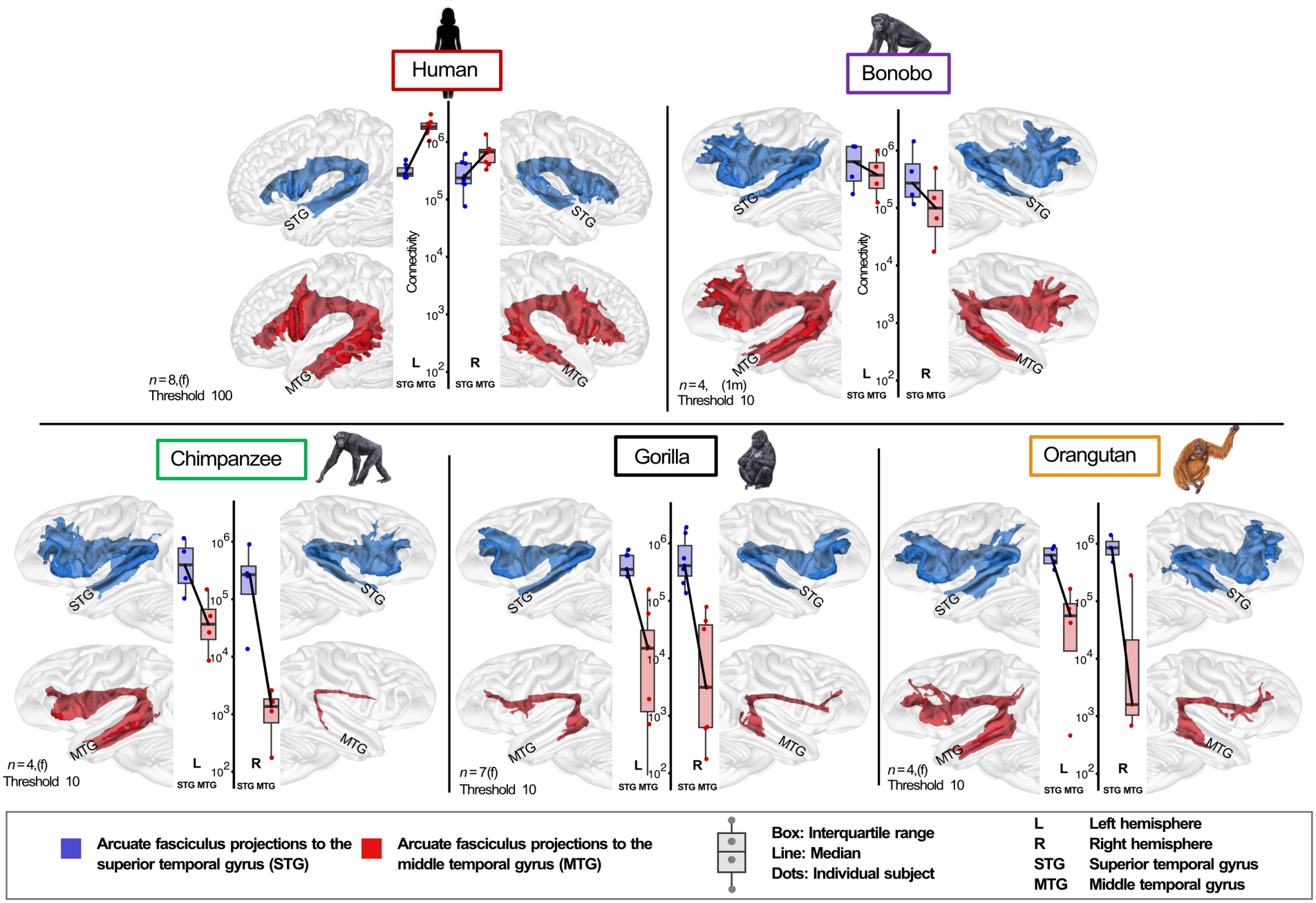
Great apes share arcuate fasciculus connections with STG and MTG but differ in their relative weighting. Group-mean AF connections with the STG (blue) and MTG (red) in the left and right hemispheres for each species (humans, n = 8; bonobos, n = 4; chimpanzees, n = 4; gorillas, n = 7; orangutans, n = 4). STG and MTG connections are shown as isosurfaces displayed for 10 probabilistic streamlines per voxel for non-human great apes and 100 streamlines per voxel for humans. This allowed optimal comparability and visualization of the shape of the pathway (see Materials and Methods). The central plots represent the normalized connectivity of each connection in the left (L) and right (R) hemisphere on a logarithmic scale, on which box sizes reflect relative rather than absolute variability; dots represent individuals, boxes the interquartile range, and horizontal lines the medians. Lines connecting the medians represent, descriptively, the relationship between the STG and MTG connectivity within each species.

### Relative MTG/STG strength distinguishes the human dorsal pathway

To compare the balance of the two temporal lobe connections within each species independently of absolute streamline numbers, we quantified their relative weighting using the MTG/STG connection ratio (Fig. 3A; table S4). Humans showed the highest MTG/STG ratio, reflecting dominance of the MTG connection, whereas chimpanzees, bonobos, gorillas, and orangutans consistently showed lower ratios (MTG 4.35x stronger than STG, 95% credible interval, CrI [1.52**-**10.07], posterior support ≥ 99.6% for this ratio being higher than that of every other great ape species). In contrast, chimpanzees, gorillas, and orangutans showed the reversed pattern, with the STG connection respectively 31x, 77x and 42 times stronger than the MTG connection. Bonobos occupied an intermediate position with the STG connection showing similar strength to the MTG connection. This ratio differed between bonobos and all other non-human great apes (posterior support ≥ 99.5%). Chimpanzees, gorillas, and orangutans showed broadly overlapping MTG/STG ratios (all posterior support for pairwise differences below 81%, Fig. 3A, mean MTG/STG ratio for bonobos: 0.56, 95% CrI [0.12**-**1.67], chimpanzees 0.03, [0.01**-**0.10], gorillas 0.01, [0.00-0.03], and orangutans 0.02, [0.00**-**0.07]). Relative weighting is thus the principal anatomical feature distinguishing the human dorsal pathway from those of the other great apes. To determine whether the species differences in the ratio arose from the STG or the MTG connection, we compared the strength of each connection separately across species.

**Figure 3.**
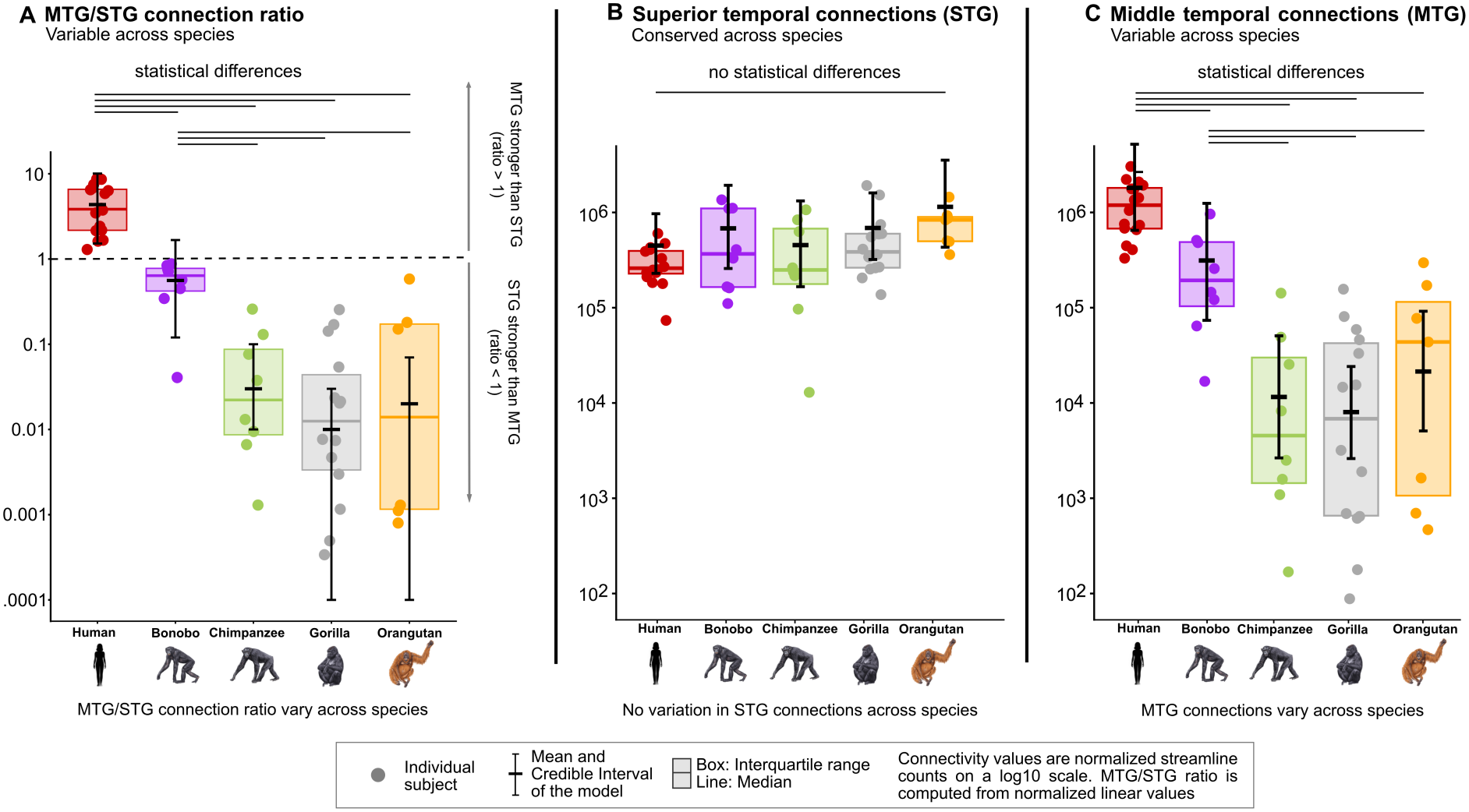
Humans differ from other great apes by a stronger relative weighting of the MTG connection. **(A)** Ratio of MTG to STG connectivity. Higher MTG/STG ratios indicate proportionally stronger AF connectivity with the MTG relative to the STG. Humans show the highest MTG/STG ratios, chimpanzees, gorillas and orangutans show the lowest ratios, and bonobos occupy an intermediate position. **(B)** STG connection strength across great apes including both hemispheres for each species. **(C)** MTG connection strength including both hemispheres. Humans show the strongest relative MTG connectivity, while bonobos show higher strength than the other non-human great apes. The data points, medians and boxes represent values from individual hemispheres (for one orangutan, only the intact hemisphere); black lines indicate Bayesian posterior estimates and whiskers indicate credible intervals.

### Species variation in MTG but not STG connection strength

STG connection strength was comparable across species, with no consistent differences between any pair of species (all posterior support < 94%; Fig. 3B; table S4). In contrast, Bayesian analysis supported credible interspecies differences (≥ 95% posterior support) in MTG connectivity (Fig. 3C). Humans showed the strongest MTG connections, with credible differences from all non-human great apes (posterior support ≥ 97.9%). Bonobos showed the second-strongest MTG connections and differed credibly from chimpanzees, gorillas, and orangutans (posterior support ≥ 99.6%), whereas these three species did not differ from one another (all posterior support < 87%). Species comparisons are reported across both hemispheres; hemispheric effects are examined below. Thus, the species differed in the strength of the conserved middle temporal connection rather than in its presence or absence.

### Shared leftward MTG connectivity asymmetry across great apes

To quantify hemispheric lateralization of the temporal connections based on streamline counts as for the other results, we computed the Asymmetry Quotient (AQ=2×(R-L)/(R+L)). Because our primary question was whether great apes as a whole show a leftward MTG asymmetry, and because per-species samples were small for lateralization (n = 3–7), we pooled the non-human great apes into one group (Model 2; table S6). MTG connections were left-lateralized in 13 out of 17 non-human individuals and all 8 human participants (Fig. 4). Humans showed a highly consistent leftward asymmetry of the MTG across participants (model AQ = -0.85, 95% CrI [-1.48, -0.06]), and non-human great apes showed a similar leftward bias (model AQ = –0.94, 95% CrI [-1.37, -0.43]) with no statistical difference between humans and other great apes in MTG lateralization (posterior support 56.8%). However, lateralization patterns were substantially more variable among non-human great ape subjects than among humans. STG connections, in contrast, did not exhibit reliable lateralization in either humans (model AQ = -0.16, 95% CrI [-0.99, 0.70]) or non-human great apes (model AQ = -0.07, 95% CrI [-0.66, 0.55]) (Fig. 4).

**Figure 4.**
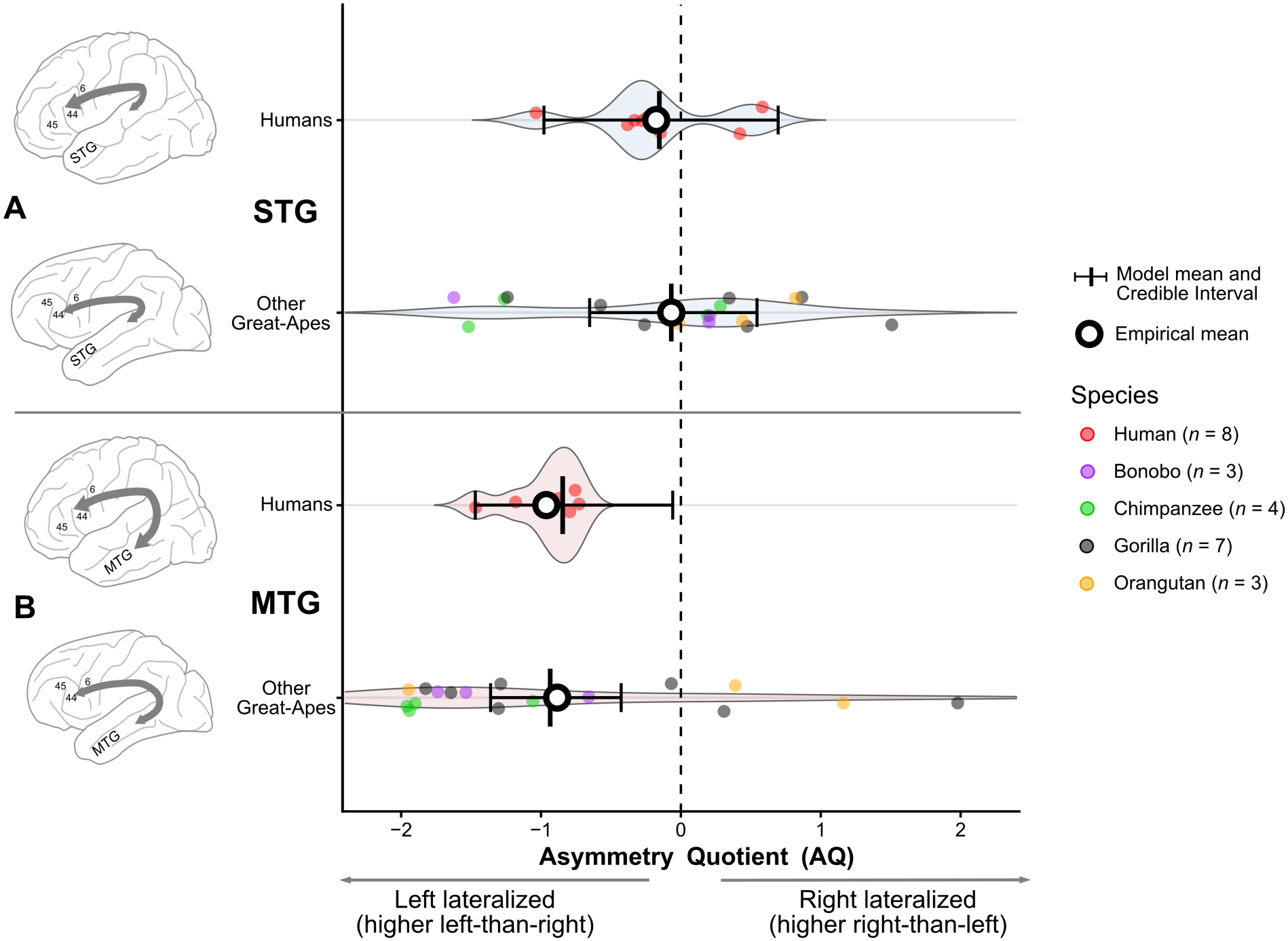
Leftward asymmetry of the MTG connection is shared by humans and other great apes. Asymmetry quotients (AQ) of the connectivity values in the right (R) and left (L) hemisphere for the STG (A) and MTG (B) connections of the AF in humans (top) and other great apes (bottom). Negative values indicate leftward asymmetry AQ=2×(R-L)/(R+L). The MTG connections did not show credible differences in leftward asymmetry across groups, whereas STG connections presented a comparatively weaker hemispheric bias across groups. Points represent individual subjects. The central black circles indicate empirical means, the black lines indicate Bayesian model mean estimates, and whiskers indicate credible intervals.

In an exploratory species-level analysis, credible leftward MTG asymmetry was present in humans, chimpanzees, and bonobos, but not in gorillas and orangutans (table S7).

## Discussion

Our results change the question on the evolution of the human language pathway. The AF connection with the MTG, long considered a human innovation, was inherited from the last common ancestor of great apes. What changed in great ape evolution was its weighting: in humans, the MTG connection of this ancestral pathway was selectively strengthened, whereas the STG connection remained stable. The neural basis of language thus arose by remodeling existing circuitry, shifting the research question from “when” this connection appeared to “why” (which selective pressures drove its strengthening).

### An ancestral architecture

The AF connection with the MTG did not evolve *de novo* in the human lineage. It was present in every great ape species, contrary to the proposal of a uniquely human MTG connection (*13–16*). Our earlier demonstration in chimpanzees (*18*) left open whether the connection was inherited or independently acquired; its presence in gorillas and orangutans, whose lineages diverged before the *Homo-Pan* split, favors inheritance (homology rather than analogy). This architecture therefore dates back at least to the last common ancestor of extant great apes, approximately 18.2-19.6 million years ago (*25*), and by inference was most likely present in all extinct hominins. In non-human great apes, the shared architecture may support their complex multimodal communication (*30–34*).

### Targeted remodeling of the MTG connection

The STG connection, associated with auditory-motor processing in communication, was stable across species and is also present in macaque monkeys, in which the AF terminates in posterior superior temporal auditory cortex without extending into more ventral temporal regions (*18*, *35*). It thus represents the evolutionarily older component of the pathway. Note that macaques lack a gyrus that can be identified as homologous to the human MTG (*18*). The MTG connection, associated in humans with lexical-semantic processing (*3*, *6*), was weak in chimpanzees, gorillas, and orangutans and dominant in humans. Together, these observations suggest a stepwise sequence: an auditory-motor STG connection shared with monkeys, a weak MTG connection present before the divergence of great apes, and its selective strengthening in the human lineage. Because only one of the two connections changed among great apes, the human phenotype is unlikely to reflect a general increase in connectivity with brain size. It indicates instead a targeted strengthening of the younger MTG pathway, which shifted the human dorsal pathway from an auditory toward a meaning-related emphasis and highlights the potential importance of the MTG connection in language evolution (e.g., *36*). More generally, the strength of an individual pathway appears to be a trait that can evolve on its own, a neuroanatomical example of the classical principle that derived phenotypes arise through modification of ancestral structures rather than *de novo* innovation (*1*, *2*, *37*).

### The bonobo case

Bonobos showed an intermediate MTG connection strength that exceeded that of chimpanzees, although the two species diverged only about two million years ago (*24*). Because the chimpanzee MTG connection resembled that of gorillas and orangutans, this pattern is most parsimoniously explained by an increase in the bonobo lineage, convergent with humans; a secondary reduction in chimpanzees would require an additional evolutionary change, but cannot be excluded. In either case, the strength of this connection was shaped by lineage-specific evolution rather than fixed across great apes.

If the bonobo phenotype reflects such convergence, it raises the question of which selective pressures shaped this connection in the human and bonobo lineages. The stronger MTG connection may relate to the species-specific social organization of bonobos. Whereas chimpanzees engage in lethal intergroup competition (*38*), bonobos tolerate and even cooperate with members of other groups (*27*). Reduced competition and greater social tolerance are thought to favor interactions that depend on attending to others’ attention and intentions (*39*, *40*). Consistent with this, bonobos make more eye contact than chimpanzees (*41*, *42*), use gaze more in communication (*43*, *44*), and perform better in social-cognitive tasks (*45*), domains that in humans rely on similar fronto-temporal pathways (*46*, *47*). Relaxed intergroup competition may thus have promoted social attention and mental-state reading in both the bonobo and the human lineage. Testing this hypothesis will require relating connectivity directly to social behavior in larger samples of both *Pan* species.

### Lateralization

The MTG connection was left-lateralized on average in both humans and the other great apes, with similar mean asymmetry despite much weaker absolute MTG connectivity in the non-human great apes. In exploratory species-level estimates, credible leftward asymmetry was present in humans, chimpanzees, and bonobos, whereas the credible intervals for gorillas and orangutans included zero (table S7). A leftward bias of the MTG connection was therefore most likely present in the last common ancestor of *Homo* and *Pan*, before their divergence about 5.5–6.3 million years ago (*25*), and quantitative remodeling in the human lineage occurred within an already lateralized ancestral connection rather than through the emergence of a novel hemispheric specialization. Whether this asymmetry dates back further, to the last common ancestor of all great apes, remains open, and the small gorilla and orangutan samples do not allow its absence to be inferred. Leftward lateralization of this white matter pathway may thus reflect an ancestral organization supporting precursor functions upon which language later built, consistent with leftward asymmetries of perisylvian grey matter areas in great apes and baboons (e.g., *9*).

### A general principle

Although demonstrated here for the dorsal language pathway, selective quantitative remodeling may be a broader mechanism in the evolution of large-scale brain networks. Comparative connectomic studies indicate that important features of network organization are conserved across primates (*48*), so species differences are likely to arise largely within a shared architecture. Changing the strength of an existing projection is plausibly a smaller step than establishing a new long-range tract, in line with the general principle that evolution more readily modifies existing developmental programs than it creates new ones (*2*, *37*). Detecting such changes requires phylogenetically comprehensive sampling: only a large set of related species separates what is conserved from what was remodeled in individual lineages.

### Limitations

With four to seven individuals per non-human species, our sample offers limited power to detect species variation, although to our knowledge it constitutes the largest diffusion MRI dataset currently available across all great ape genera. Nevertheless, the bonobo differences were large enough to be detected robustly. Because the bonobo sample included one male and one juvenile (5 years), in whom the AF may still be maturing, we repeated all analyses leaving out each bonobo in turn. The bonobo contrasts for the MTG/STG ratio remained credible in all cases as did the higher MTG strength of bonobos compared with chimpanzees, gorillas, and orangutans (posterior support ≥ 98.3% (table S5). Our available non-human sample only included female individuals (with the one bonobo exception) from zoological institutions. Captive living conditions could influence quantitative measures (*18*), but they are unlikely to explain the presence of both the STG and MTG connections in every sampled genus. Because the sample consisted almost exclusively of females, possible sex differences in AF organization could not be assessed. Larger samples including both sexes, combined with histological validation and developmental data, will allow further refinement of the ancestral-state inference.

Human data were acquired in vivo at 3 T (1.3 mm, *b* = 1000 s/mm²), whereas non-human great ape data were acquired postmortem at 9.4 T (0.5 mm, *b* = 5000 s/mm²). Our main outcome measures, the MTG/STG connectivity ratio and the asymmetry quotient, are normalized within each individual, which reduces their sensitivity to such global differences in acquisition. Moreover, acquisition differences would be expected to affect all reconstructed connections in the same way, yet STG connectivity was comparable across species while MTG connectivity differed markedly. The non-human great apes, all scanned with the same protocol, also differed in MTG connectivity, with bonobos exceeding chimpanzees, gorillas, and orangutans. Together, these observations argue against a global methodological explanation.

### Conclusions

Three implications follow the results. First, accounts of language evolution that rest on a novel fiber pathway need revision: the MTG pathway was already present before the divergence of great apes, and what changed in the human lineage was its strength. Second, the two temporal pathways of the AF evolved independently: the older STG pathway remained stable, whereas the younger MTG pathway changed in strength along individual lineages, increasing in bonobos and becoming dominant in humans, where it is linked to lexical-semantic processing. Neural circuits leave no fossil record, but complete sampling of our closest living relatives makes their evolutionary history accessible. Finally, if such independent reweighting of pathways is a general mechanism, comparable changes should be found in other networks that support species-specific cognition.

## Materials and Methods

### Study design

This study aimed to reconstruct the ancestral organization of the human dorsal language pathway by comparing diffusion MRI tractography across all extant great ape genera. We acquired postmortem diffusion MRI data from ethically sourced brains of non-human great apes and in vivo data from humans, defined regions of interest (ROIs) on the basis of identical anatomical landmarks in all species and applied the same tractography and quantification procedures to all datasets.

### Specimens and participants

Our available sample only included female individuals for orangutans and gorillas and bonobos (with one exception). Therefore, to limit covariate influence, we included available non-human samples of the same sex (female), age class and similar environmental exposure obtained from accredited European zoological institutions after the animals had died naturally or unavoidably (see Ethics). Because of limited subject availability, the bonobo sample also included one male and one juvenile. The sample included chimpanzees (*Pan troglodytes*; *n* = 4, all female, 41-47 years), bonobos (*Pan paniscus*; *n* = 4, three female and one male, 5–72 years), western lowland gorillas (*Gorilla gorilla*; *n* = 7, all female, 33–48 years), and orangutans (*Pongo abelii*, *n* = 3; *Pongo pygmaeus*, n = 1; all female, 19–52 years). Table S1 lists the species or subspecies, age, sex, and any hemispheric damage for each specimen. Brains were extracted within 13 ± 11 h (mean ± SD) after death and immersion-fixed in 4% paraformaldehyde in phosphate-buffered saline (PBS, pH 7.4) for at least 8 weeks. To prevent over-fixation, they were then transferred to PBS for rehydration and scanned with the protocol described below (*49*). Tissue quality, integrity, and fixation of all brains were assessed by MRI and histological screening (*50*), and damaged tissue was excluded (table S1).

The chimpanzee sample comprises all female zoo-housed chimpanzees from our previous comparative diffusion MRI study (*18*), and the human comparison dataset comprised all eight female participants of that study (age range 27–33 years, mean = 29, SD = 2.2). The tissue currently available from the other great ape genera includes no specimens from field sites and no males, with the exception of one male bonobo, who was included to increase the small bonobo sample. Restricting the datasets to females minimized potential effects of sex and maintained continuity with our previous analyses. Two specimens had a lesion in one hemisphere (table S1). In one orangutan, a lesion of the right hemisphere precluded tractography; only its left hemisphere entered Model 1 (see Statistical analysis). In one bonobo (bonobo 2, fig. S3), a small lesion (< 1 cm) in the left middle MTG, which occurred after brain extraction, truncated the MTG tract. Although the tract core was fully reconstructed and its strength appeared normal, we could not rule out that left MTG connectivity was underestimated, which would bias the AQ more than the species-level strength comparison. We therefore retained this specimen in Model 1 but excluded it from Model 2.

### Ethics

Accredited European zoological institutions donated the great ape brains after the animals had died of natural causes or, in rare cases, had been euthanized by veterinarians because of terminal medical conditions. No one involved in this research influenced the timing or circumstances of death. The National Research and Animal Welfare Authorities of the countries of origin and the Ethics Committee for Field Research of the Max Planck Society approved the collection, transport, storage, and imaging of the postmortem specimens. Our research adheres to the IUCN best-practice guidelines for health monitoring and disease control in great ape populations and complies with local legislation and institutional requirements. Because the study used exclusively postmortem tissue, it involved no procedures on living animals. All human participants gave written informed consent before taking part. The ethics committee of the Medical Faculty of the University of Leipzig approved the acquisition of the human data (Ref. 447-15-21122015) in accordance with the Declaration of Helsinki.

### Diffusion MRI acquisition

As described previously (*18*), each postmortem great ape brain was scanned individually in a spherical container filled with perfluoropolyether (PFPE; Fomblin, Syensqo), stabilized with foam padding to minimize mechanical vibration during acquisition, and sealed in additional synthetic foil (*29*). Diffusion MRI data were acquired on a 9.4 T Bruker BioSpec 94/30 system equipped with 300 mT/m gradients, using a 3D segmented spin-echo echo-planar imaging (EPI) sequence (500 μm isotropic resolution, b = 5000 s/mm², 56 diffusion directions, three b0 images, TE = 58.9 ms, TR = 1000 ms, matrix = 240 × 192 × 144, EPI segmentation factor = 32; *49*, *51*). Matching noise maps and five multi-flip-angle FLASH structural images were additionally acquired for preprocessing and tissue segmentation. Acquisition took approximately 90 h per specimen. Human diffusion MRI data were acquired on a 3 T Siemens Prisma scanner with a 32-channel head coil (1.3 mm isotropic resolution, *b* = 1000 s/mm², 60 diffusion directions, seven *b*0 images, TE = 75 ms, TR = 6 s, three repetitions, reverse phase-encoded *b*0 images), together with a 1 mm isotropic anatomical image.

### Diffusion MRI preprocessing

All datasets were preprocessed following the same principles. For the postmortem data, preprocessing comprised signal debiasing, denoising, 3D Gibbs-ringing correction, field-drift correction, eddy-current correction, and motion correction using FSL (v6.0; http://www.fmrib.ox.ac.uk/fsl; *52*) and MRtrix3 (v3.0; https://www.mrtrix.org; *53*). Structural images were segmented into gray and white matter using multi-contrast fuzzy c-means clustering. Owing to the hardware and sequence characteristics of the in vivo acquisition, the human data required only motion, eddy-current, and susceptibility distortion correction (*54*). For all datasets, a multi-fiber probabilistic model of fiber orientations was then estimated for tractography using the FSL software BedpostX (*55*).

### Registration and regions of interest (ROI)

To apply identical anatomical definitions across the great ape species and to map the ROIs automatically to each individual, all non-human great ape datasets were registered nonlinearly to the high-resolution chimpanzee reference template JUNA (*56*) using symmetric normalization (SyN) in ANTs (v2.3.5; *57*). Two experts in primate neuroanatomy (YB, AA) then evaluated the alignment of numerous cortical and subcortical landmarks, covering all major gyri and sulci, subcortical and brainstem nuclei, and the cerebellar lobes. All landmarks aligned robustly between the registered template and the individual brain in every species, and all warped ROIs aligned with the corresponding landmarks in each individual brain. Using the chimpanzee template for all non-human great apes is therefore unlikely to have introduced a species-specific bias into this analysis.

ROIs for probabilistic tractography were defined in the JUNA template as in our previous work (*18*): a parietal seed ROI in the central part of the AF, a frontal waypoint mask, and two separate temporal waypoint masks in the posterior superior temporal gyrus (STG) and the posterior middle temporal gyrus (MTG). In contrast to our previous work, the parietal seed ROI was enlarged laterally, consistent with previous studies (*10*, *14*, *58*), so that it also captured the most lateral part of the AF. This enlargement increased the absolute connectivity values relative to our previous results but did not change the qualitative pattern in chimpanzees: the presence of the MTG connection, the dominance of the STG connection, and the leftward asymmetry of the MTG connection. Because connectivity values and tractography maps were normalized by seed ROI size, the visualization thresholds derived in our previous study remained applicable. These masks were then transformed into each individual brain using the nonlinear deformation fields computed during template registration. Exclusion masks covered the insula, the extreme capsule, a coronal plane posterior to the parietal lobe, and the interhemispheric plane. The reciprocal temporal ROI served as an additional exclusion mask (MTG when targeting STG, and vice versa). The inferior temporal gyrus (ITG) was not included either as a waypoint or as an exclusion mask, so we cannot exclude that parts of the AF also reach this region. Fig. S1 shows the exact location of all ROIs for the non-human great apes; all masks and tractography results are openly available (see Data and code availability).

For the human participants, ROIs were defined in the standard space of the Montreal Neurological Institute (MNI) using the same clearly identifiable anatomical landmarks and transferred to each individual with the same registration procedure (ANTs SyN) to ensure homology across species. Fig. S2 shows all ROIs in the human template.

### Tractography and connectivity quantification

Connectivity strength was estimated with standardized, observer-independent probabilistic tractography using a crossing-fiber model (*55*), separately for the AF connections with the STG and the MTG in each brain and hemisphere. Using FSL (probtrackx2), 20,000 streamlines were seeded in every voxel of the parietal seed mask (using default parameters). A streamline counted toward the connectivity measure if it reached both the frontal waypoint mask and the respective temporal waypoint mask without entering an exclusion mask. Tractography was restricted to the white matter mask, dilated by one voxel, to prevent false-positive connections crossing sulci through the gray matter. To account for differences in brain size and seed ROI size, the number of retained streamlines was divided by the number of voxels in the seed ROI and, for readability, multiplied by 1000 (the average seed ROI size). To exclude potential false-positive connections, we required a minimum of 50 (raw) streamlines for a tract to be considered robust; all tracts in all individuals exceeded this threshold.

The relative dominance of the MTG and STG connections was quantified as the ratio of MTG to STG connectivity. Values greater than 1 indicate MTG dominance, and values smaller than 1 indicate STG dominance. For the statistical analysis of the differences in this ratio between species, the values of the left and right hemispheres entered one common model as separate observations for each individual. Hemispheric asymmetry of the MTG and STG connections was quantified with the asymmetry quotient AQ=2×(R-L)/(R+L), where R and L denote connectivity in the right and left hemisphere; positive values indicate rightward and negative values leftward asymmetry. Because both the MTG/STG ratio and the AQ are normalized within each individual, they are largely insensitive to differences in brain size, postmortem interval and global acquisition conditions between humans and other great apes (see Discussion).

For visualization, individual tractography maps (3D volumes of streamline counts per voxel) were scaled by seed ROI size and multiplied by 1000, as for the connectivity values, log-transformed, normalized to template space, and averaged across individuals within each species. A threshold then displayed the core of the tract and removed the low-probability, highly variable streamlines that represent false-positive connections in probabilistic tractography. A sensitivity analysis in our previous study (*18*, SI) showed that a threshold of 100 best depicts the core of the tract in humans and a threshold of 10 in chimpanzees. In that study, the thresholded probabilistic tractograms closely matched the reconstructions obtained with more conservative deterministic tractography in humans and chimpanzees (*18*), which supports the validity of this approach. We adopted these thresholds and applied the chimpanzee threshold to all non-human great apes. The visualization thresholds do not affect the quantitative analyses, which form the core of this study. All individual tractography results are shown in fig. S3 for the non-human great apes and in fig. S4 for the human participants.

### Statistical analysis

We used Bayesian generalized linear mixed models (GLMMs) to test for species differences in the connectivity strength of the STG and MTG connections and in their ratio (Model 1), and for differences in hemispheric asymmetry between humans and other great apes (Model 2). We chose Bayesian estimation because it quantifies the relative support for competing evolutionary hypotheses and provides full posterior distributions of all parameter estimates. All models were fitted with the function ‘brm’ of the brms package (v2.23.0; *59*) in R (v4.6.1; *60*). To evaluate Markov chain Monte Carlo (MCMC) convergence, we visually inspected trace plots (function ‘mcmc_plot’) to confirm chain stationarity and good mixing. Convergence was quantitatively verified by ensuring all potential scale reduction factors (R̂) were ≤ 1.01. Posterior predictive checks (function ‘pp_check’) confirmed adequate model fit (Figure S5-S8).

Model 1 used a log-normal error distribution because connectivity values are strictly positive and right-skewed. Fixed effects comprised hemisphere (left, right), connection (STG, MTG), species (humans, bonobos, chimpanzees, gorillas, orangutans), and the interaction between hemisphere and connection and between connection and species. Each data point was constituted of one value for each tract for each hemisphere (i.e., 4 datapoints per subject). We also included a random intercept for each individual to capture baseline differences between brains, and random slopes for hemisphere and connection to capture individual differences in these effects. The MTG/STG ratio of each species was derived from the posterior distribution of Model 1.

Model 2 used a Beta error distribution because the asymmetry quotient (AQ) is bounded between -2 and 2 and therefore does not meet the assumptions of a normal distribution. We linearly rescaled the AQ to the unit interval (0, 1) as AQ_beta = (AQ + 2) / 4 to meet the distributional requirements of a Beta regression. Fixed effects comprised group (humans, other great apes), connection (STG, MTG), and their interaction. As for Model 1, we included a random intercept for each individual to account for the two AQ values (STG and MTG) per individual. We pooled the non-human great apes into one group because our primary question was whether great apes as a whole show, as humans do, a leftward asymmetry of the MTG connection. Posterior distributions were back-transformed to the original scale as AQ = 4 × AQ_beta -2.

### Additional species-level asymmetry model

In a complementary model (Model 2b), we explored lateralization in each species, using the same structure as Model 2 but with species (five levels) instead of group, its interaction with connection (STG, MTG), and a random intercept for each individual. Given the small per-species samples and the exclusion of two individuals in this analysis (*n* = 3 to 8), we consider these results as preliminary and report them only in the supplementary materials (table S7).

We report posterior means (with standard deviations) and 95% credible intervals (CrIs). For Model 1, pairwise differences in connection strength, MTG/STG ratios, and pairwise ratio comparisons were computed draw-by-draw from the posterior expectations on the response scale, using the functions ‘add_epred_draws’ (tidybayes package) and ‘posterior_epred’ (brms package). For Models 2 and 2b, that used a Beta regression on scaled lateralization indices, we extracted marginal posterior draws on the logit scale with ‘emmeans’ (emmeans package) and ‘gather_emmeans_draws’ (tidybayes package), back-transformed them to the AQ scale (4 × plogis(x) - 2) and computed pairwise differences with ‘compare_levels’ and ‘mean_qi (tidybayes package). Posterior support was quantified as the percentage of posterior draws with the same sign as the posterior mean (difference above or below 0, or ratio above or below 1). We treated contrasts with 95% or higher posterior support as credible evidence for a difference. We provide convergence diagnostics and posterior predictive checks for all models in the supplementary materials (Figs. S5–S8).

### Leave-one-out sensitivity analysis

Because the bonobo sample, unlike those of the other species, included an adult male and a juvenile, we tested whether the bonobo results depended on individual animals. We therefore refitted Model 1 four times, each time excluding one bonobo, and recomputed all species contrasts for the MTG/STG ratio and for STG and MTG connection strength. This leave one out procedure produced repeatedly results that were in line with the full sample and showing in particular a clear statistical support for stronger MTG connection in bonobos than in all other non-human great ape species. All refits converged (R̂ ≤ 1.01); the results are reported in table S5 and the Supplementary Text.

## Acknowledgments

We thank all European zoological institutions that provided brains of great apes from all genera and thereby made this study possible. In particular, we thank the zoos of Berlin, Dortmund, Frankfurt, Gelsenkirchen, Heidelberg, Leipzig, Münster, Nuremberg, Stuttgart, and Wuppertal, Kolmården Wildlife Park, Twycross Zoo, and Chessington World of Adventures. We are especially grateful to the colleagues at these institutions who facilitated the donations: and the involved persons: Jörg Beckmann, Dag Encke, Dominik Fischer, Lisa Grund, Sabrina Linn, Carsten Ludwig, Torsten Møller, Laura Platner, Nicole Schauerte, Philip Steve, Sandra Reichler-Danielowski. We thank all members of the Evolution of Brain Connectivity (EBC) project and Felizitas Wermter for her help in the data acquisition. We also thank Sofie L. Valk and Sylvia Wirth for their thoughtful comments on this manuscript.

## Author contributions

Study conceptualization: YB, AA, CE, ADF. Project conceptualization: ADF, CC, PG, RMW, AA. Methodology: AA, YB, CGB, CE, MP, CB, GO. Acquired MRI data: CE, AA, YB, MP, CB. Formal analysis: GO, AA, YB, CGB. Visualization: YB, AA. Funding acquisition: ADF, AA, PG, RMW, CC. Supervision: YB, AA. Writing – original draft: YB, AA, GO, CGB. Acquired brain specimens: EBC Consortium; TG, CJ, PG, RMW, CC. Writing, review & editing: GO, YB, AA, CGB, PG, SEF, RMW, CC, ADF.

## Data, code, and materials availability

All data supporting the findings of this study, including individual tractography data, ROI definitions, and connectivity values, have been deposited in the repository of the Max Planck Digital Library. Great ape brain tissue is subject to project restrictions; requests should be directed to AA. The code for diffusion MRI preprocessing and analysis is available at https://github.com/mpaquette/EBC_dMRI_Preprocessing/tree/fullproc. The code for the statistical analyses is available at https://github.com/tozbu/AF_apes.

