## Supplementary Material for "White Matter Tracts of All Great Apes Reveal Remodeling of Ancestral Circuits for Human Language"

Corresponding author: beckery@cbs.mpg.de


**The PDF file includes:**

Materials and Methods
Figs. S1 to S7
Tables S1 to S7
Data S1

### Materials and Methods

#### Specimen information

| Species | Subject | Taxon | Age (years) | Sex | Hemispheres analyzed | Lateralization analysis (Model 2) |
|---|---|---|---|---|---|---|
| **Bonobo** | Bonobo 1 | *Pan paniscus* | 31 | m | both | yes |
| | Bonobo 2[a] | *Pan paniscus* | 13 | f | both | no |
| | Bonobo 3[c] | *Pan paniscus* | 5 | f | both | yes |
| | Bonobo 4 | *Pan paniscus* | 72 | f | both | yes |
| **Chimpanzee** | Chimpanzee 1 | *Pan troglodytes verus* | 47 | f | both | yes |
| | Chimpanzee 2 | *Pan troglodytes hybrid* | 44 | f | both | yes |
| | Chimpanzee 3 | *Pan troglodytes schweinfurthii* | 43 | f | both | yes |
| | Chimpanzee 4 | *Pan troglodytes verus* | 41 | f | both | yes |
| **Gorilla** | Gorilla 1 | *Gorilla gorilla gorilla* | 33 | f | both | yes |
| | Gorilla 2 | *Gorilla gorilla gorilla* | 43 | f | both | yes |
| | Gorilla 3 | *Gorilla gorilla gorilla* | 33 | f | both | yes |
| | Gorilla 4 | *Gorilla gorilla gorilla* | 33 | f | both | yes |
| | Gorilla 5[d] | *Gorilla gorilla gorilla* | >40 | f | both | yes |
| | Gorilla 6 | *Gorilla gorilla gorilla* | 40 | f | both | yes |
| | Gorilla 7 | *Gorilla gorilla gorilla* | 48 | f | both | yes |
| **Orangutan** | Orangutan 1 | *Pongo abelii* | 27 | f | both | yes |
| | Orangutan 2 | *Pongo abelii* | 19 | f | both | yes |
| | Orangutan 3 | *Pongo pygmaeus* | 52 | f | both | yes |
| | Orangutan 4[b] | *Pongo abelii* | 50 | f | left only | no |

**Table S1. Specimen information.** Species, taxon, age at death, sex, and hemispheres included in the analyses for each non-human great ape. All brains were scanned postmortem. Subject labels correspond to Data S1 and fig. S3. [a] Small lesion (< 1 cm) in the left middle MTG that occurred after brain extraction; retained in Model 1 but excluded from the lateralization analysis. [b] Large documented lesion in the right hemisphere that precluded tractography; only the left hemisphere was analyzed (Model 1). [c] Juvenile. [d] Exact age unknown.

<u>Seed and exclusion ROIs for probabilistic tractography</u>

**Fig. S1.**

**A)**

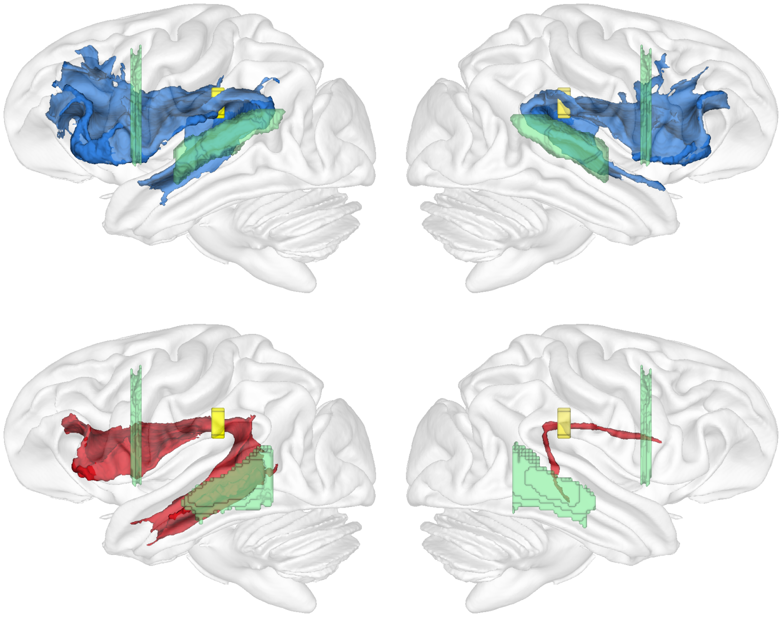

**B)**

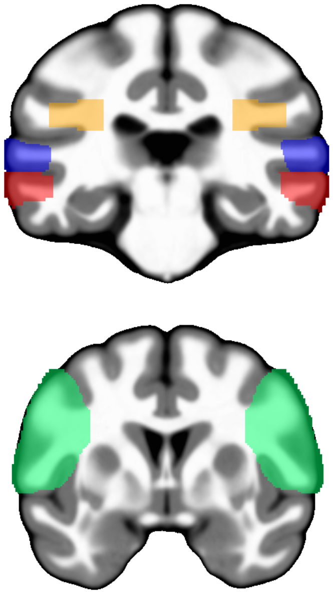

**C)**

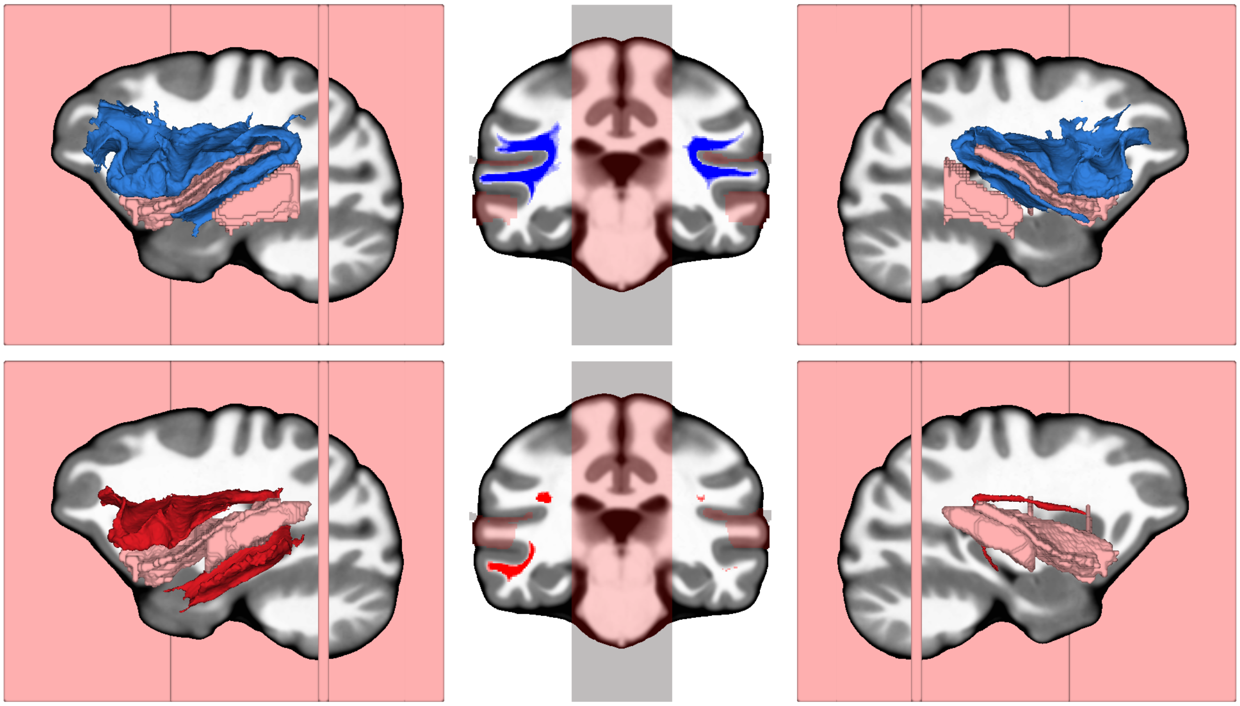

**Fig. S1. Seed, waypoint, and exclusion masks for probabilistic tractography in non-human great apes. A.** Parietal seed ROI (yellow) in the core of the arcuate fasciculus, STG, MTG and frontal waypoint masks (green) on the surface of the JUNA template, shown with the mean STG and MTG tracts for the chimpanzees for illustration. **B.** Coronal sections showing seed ROIs (yellow), the STG (blue) and MTG (red) waypoint masks (top) and the frontal waypoint masks (green, bottom). **C.** Exclusion masks (pink) including Sylvian fissure, insula, extreme capsule, and central interhemispheric section for the STG (top) and MTG (bottom) connections. The masks for the two connections differ only in the temporal lobe: STG tracking additionally used the MTG mask as an exclusion mask, and vice versa. The ROIs and the example tract are shown in surface representation with a parasagittal slice of the template. The middle panel shows coronal slice with exclusion masks and tracts shown as a transparent overlay. All masks are available at (https://openscience.cbs.mpdl.mpg.de/ebc/af-mtg_tractography/tractography_data_ apes.zip).

**Fig. S2.**

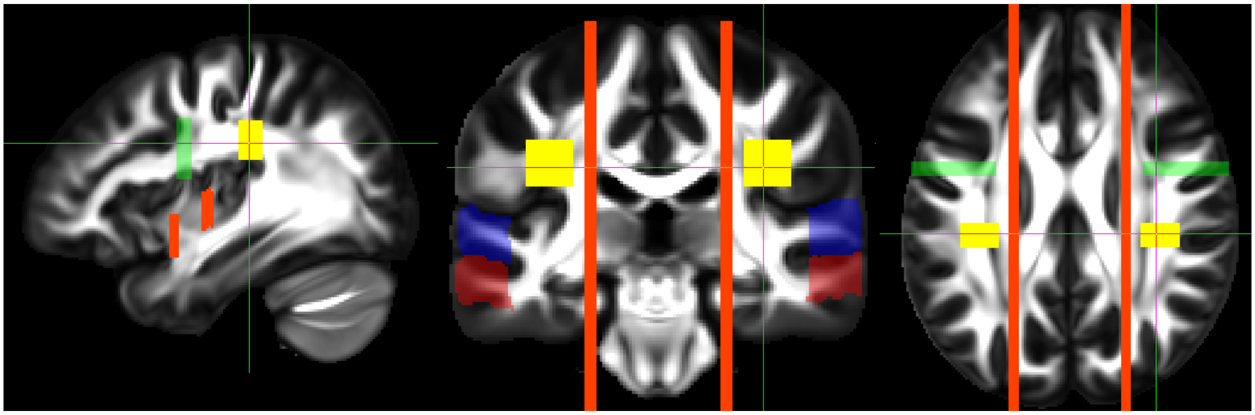

**Fig. S2. Seed, waypoint, and exclusion masks for probabilistic tractography in humans.** Sections showing seed ROIs (yellow), the STG (blue) and MTG (dark red) waypoint masks (top) and the frontal waypoint masks (green). Exclusion masks (light red) including insula, extreme capsule, and parasagittal interhemispheric section superimposed on the human FSL FA template in MNI space.

### Individual tractography results of all non-human great apes and human participants

**Fig. S3.**

| | |
|---|---|
| Bonobo 1<br>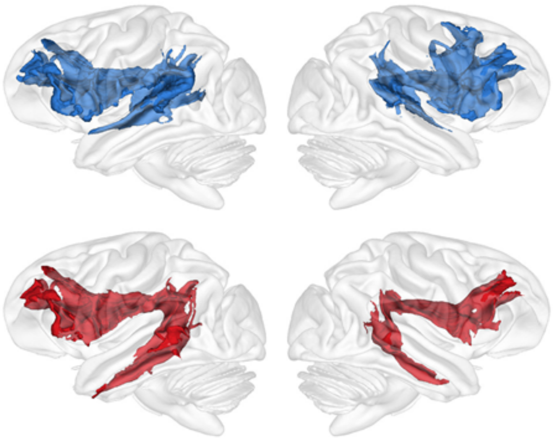 | Bonobo 2 (small lesion in left MTG)<br>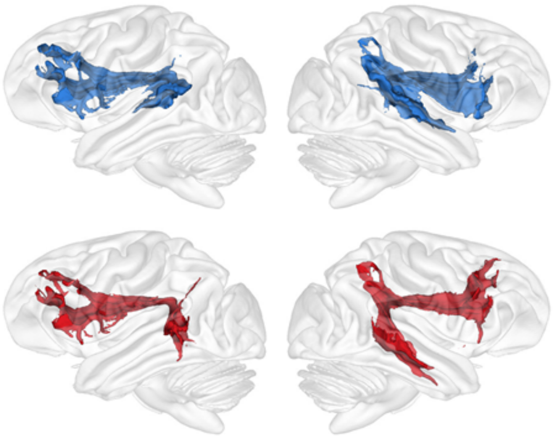 |
| Bonobo 3<br>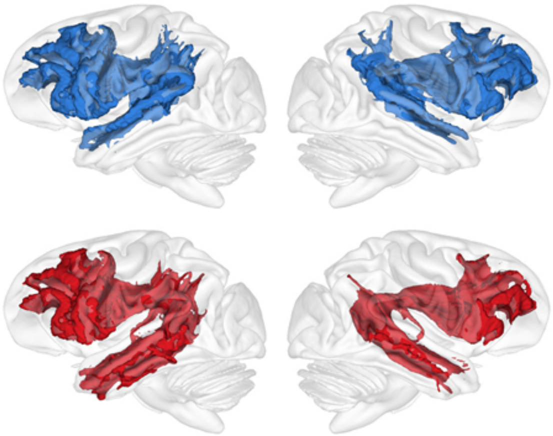 | Bonobo 4<br>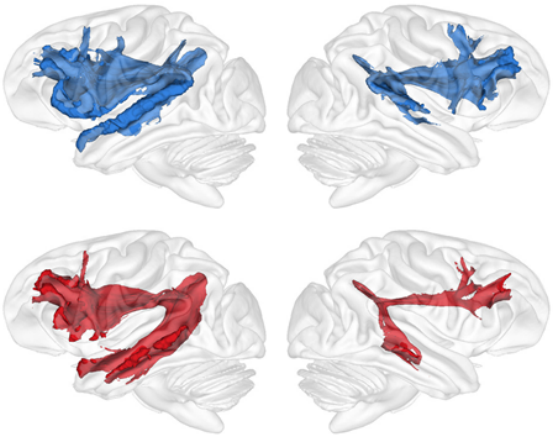 |
| Chimpanzee 1<br>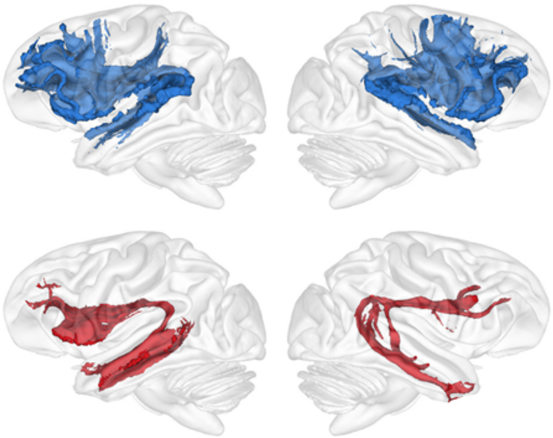 | Chimpanzee 2<br>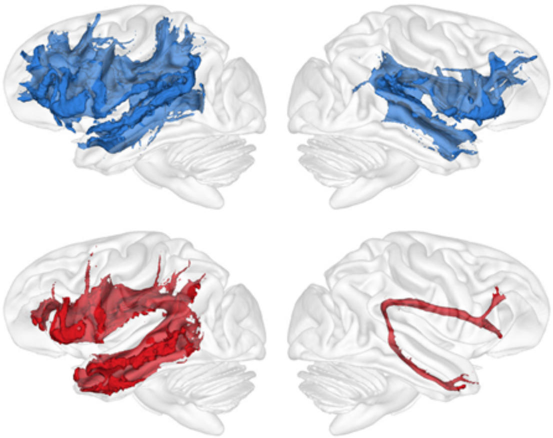 |

| | |
|---|---|
| Chimpanzee 3<br>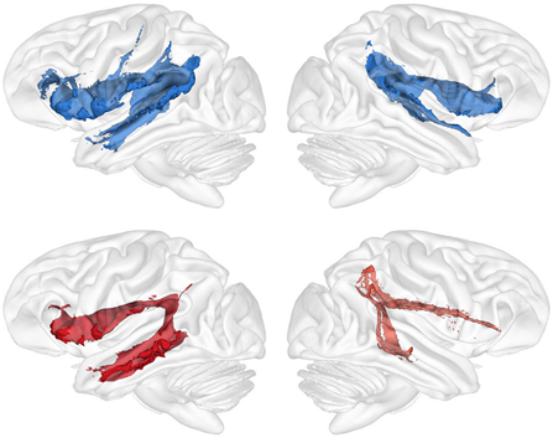<br>. thr =2 | Chimpanzee 4<br>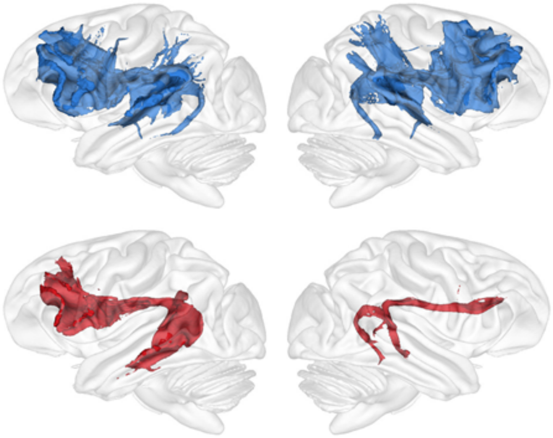 |
| Gorilla 1<br>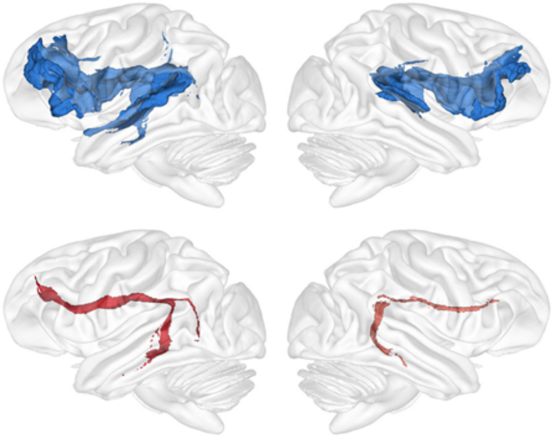<br>. thr = 2 | Gorilla 2<br>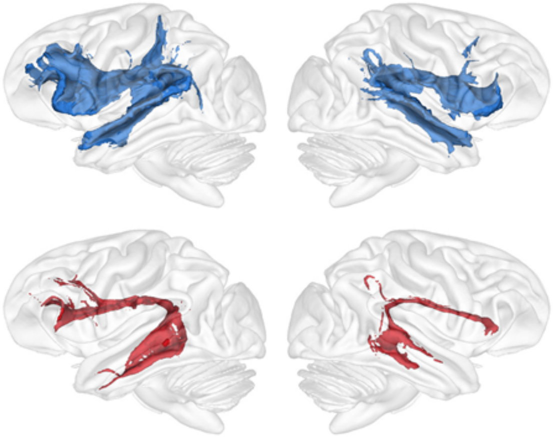 |
| Gorilla 3<br>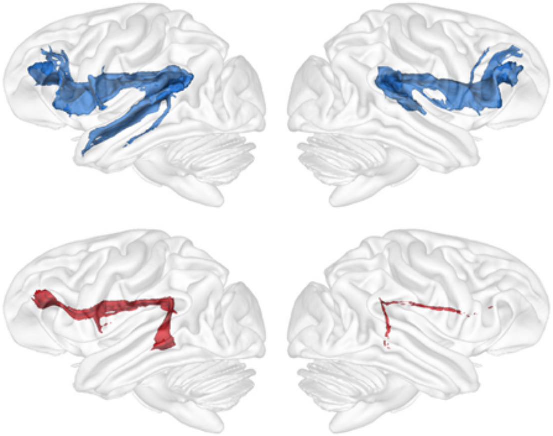 | Gorilla 4<br>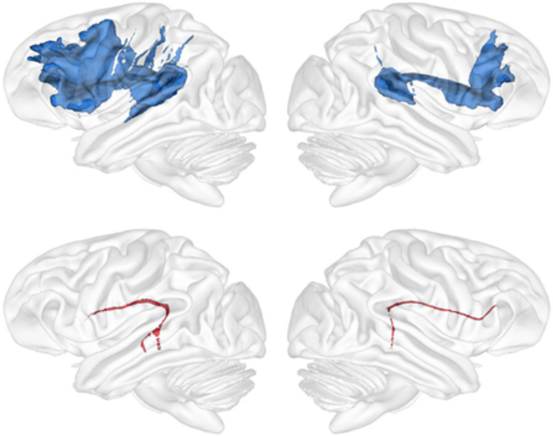 |

| | |
|---|---|
| Gorilla 5<br>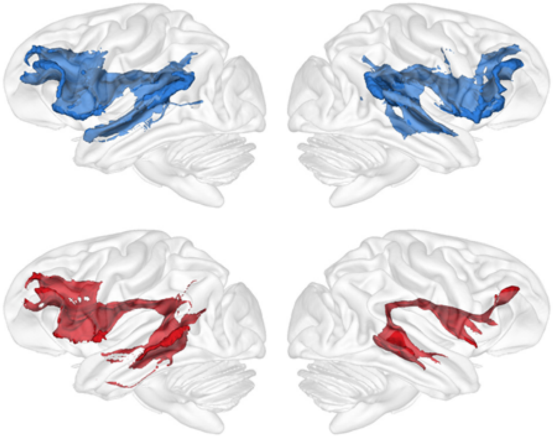 | Gorilla 6<br>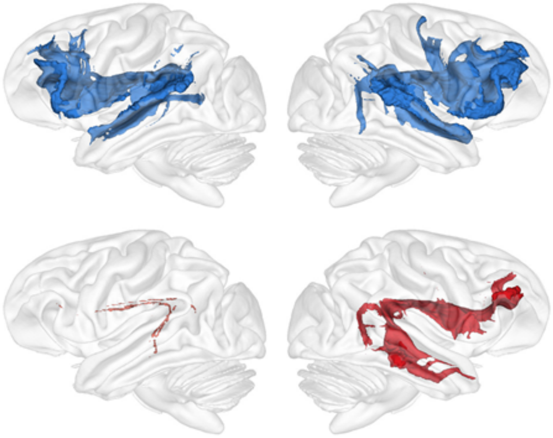<br>thr =2 |
| Gorilla 7<br>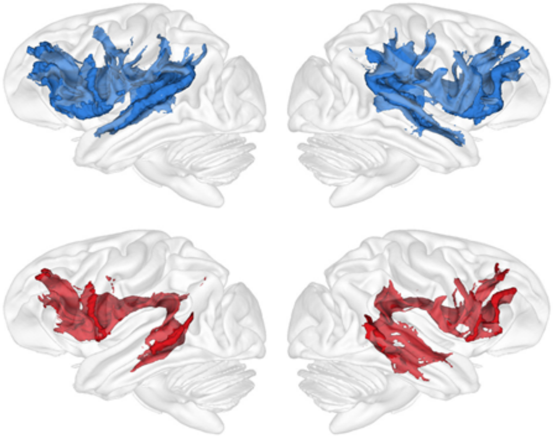 | |
| Orangutan 1<br>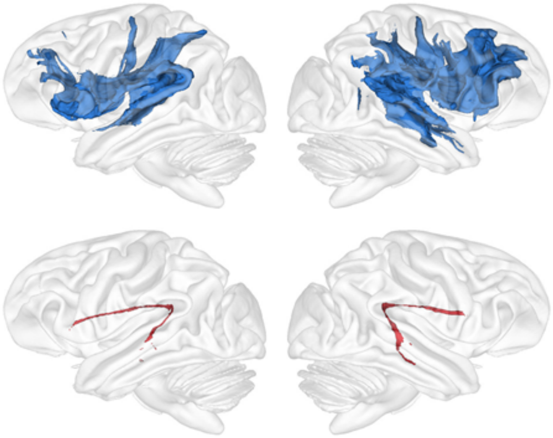 | Orangutan 2<br>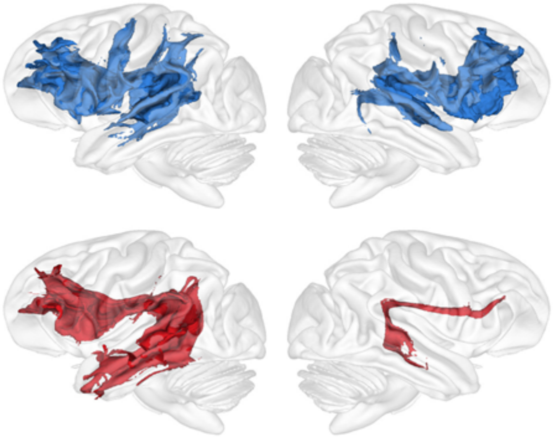 |

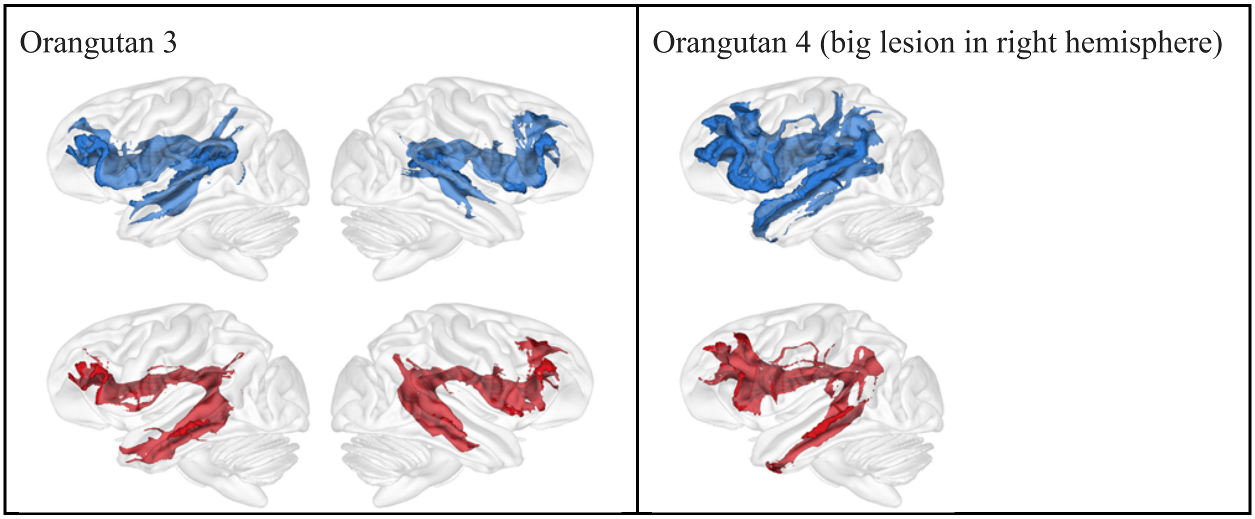


**Fig. S3. Individual tractography results.** The figure shows the STG and MTG tractography results per individual and hemisphere. It shows that the AF connects with both the STG and the MTG in every individual. The tractography results are presented with an iso-value of 10 streamlines per voxel. For three MTG connections, this threshold was lowered (thr = 2). For orangutan 4, only the left hemisphere was analyzed. For bonobo 2, the MTG tract was interrupted by a lesion in the middle MTG. This tract was therefore excluded from the lateralization analysis.

**Fig. S4.**

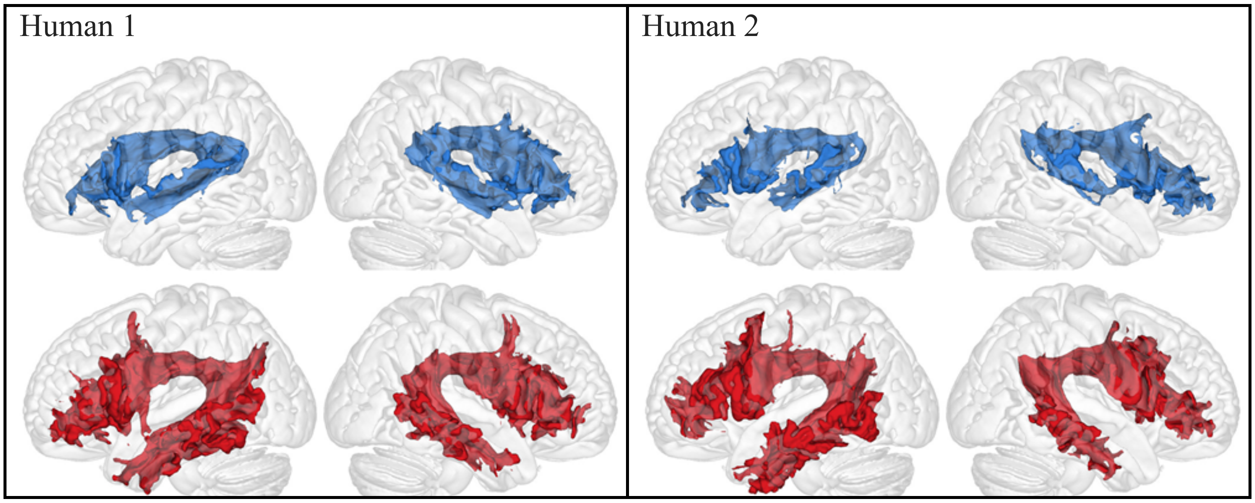

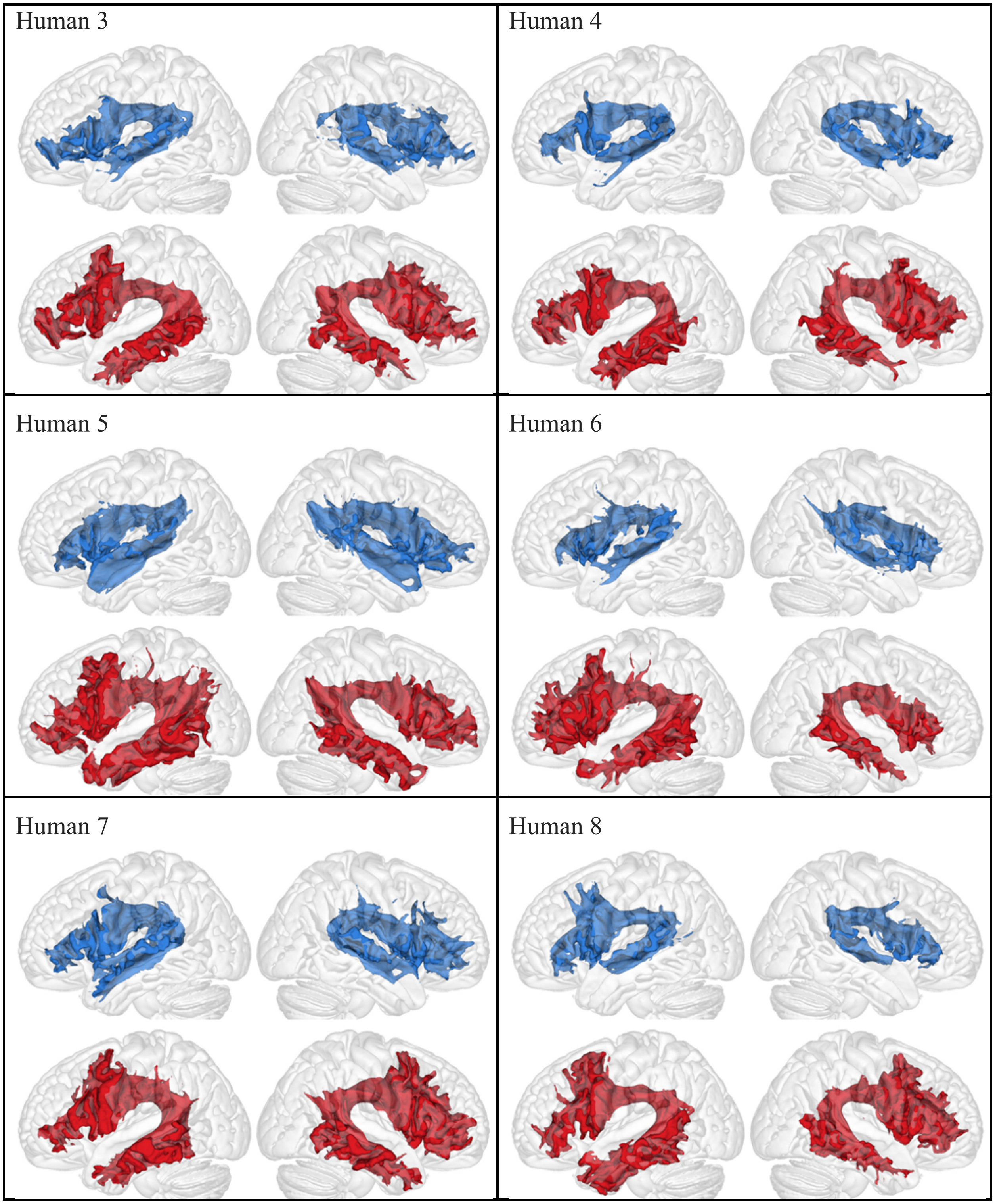



**Fig. S4. Individual tractography results of the human participants.** The figure shows the STG and MTG tractography results per individual and hemisphere. It shows the classical AF connections with both the STG and the MTG in all human participants. The tractography results are presented with an iso-value of 100 streamlines per voxel (10 times higher threshold as in the other great apes in fig. S3).

#### Details of statistical analyses

We specified Model 1 using the following formula:

$$\text{linear.value} \sim \text{L.R} \times \text{STG.MTG} + \text{STG.MTG} \times \text{species} + (1 + \text{l.r.c} + \text{stg.mtg.c} \mid \text{id})$$

with a log-normal likelihood. In the fixed-effects portion of the formula, L.R * STG.MTG correspond to the interaction between the main effects of hemisphere (L.R: left vs. right) and connection (STG.MTG). Including this interaction allows testing whether the relative strength of STG and MTG differs between the two hemispheres. The term STG.MTG * species corresponds to the interaction between connection (STG.MTG) and the main effect of species (5 levels: bonobos, chimpanzees, gorillas, humans and orangutans). This interaction tests whether connection differences vary across species.

In the random-effects portion, (1 + l.r.c + stg.mtg.c | id) specifies by-subject (id) random intercepts (1) and correlated random slopes for hemisphere (l.r.c; 0 = left, 1 = right) and connection (stg.mtg.c; 0 = MTG, 1 = STG), accounting for repeated measures and accounting for individual baseline levels as well as individual-specific hemispheric and connection slopes.

Table S2 reports Model 1 with the left hemisphere as reference. For all species estimates, ratios, and contrasts (tables S4 and S5), we refitted the model with a mean-centered hemisphere effect (l.r.c2), so that predictions represent the average of both hemispheres.

We specified Model 2 using the following formula:

$$\text{AQ\_beta} \sim \text{species} \times \text{STG.MTG} + (1 \mid \text{id})$$

with a Beta likelihood, where AQ_beta is the asymmetry quotient modeled with a Beta likelihood (family = "Beta") to account for bounded proportional data on (0, 1). In the fixed-effects portion of the formula, species * STG.MTG corresponds to the interaction between the main effects of group (2 levels—great apes pooled vs. humans) and connection (STG.MTG). Including this interaction allows testing whether asymmetry (AQ_beta) differs between great apes and humans and whether this group difference varies across connections.

In the random-effects portion, (1 | id) specifies by-subject (id) random intercepts (1), accounting for repeated measures across connections within individuals and individual-specific baseline levels of asymmetry.

Model 2b had the same structure, with species (five levels) instead of group:

$$\text{AQ\_beta} \sim \text{species} \times \text{STG.MTG} + (1 \mid \text{id}).$$

We report the posterior estimates per species; given the small samples, we did not compute pairwise species comparisons.

All models were estimated via Hamiltonian Monte Carlo (No-U-Turn Sampler) across 4 chains of 4,000 iterations each (2,000 warm-up iterations per chain; 8,000 post-warm-up draws in total) with adapt_delta = 0.90 to support divergent-free sampling.

**Prior specification.** We used the default priors generated by brms for both models. In **Model 1**, all population-level fixed-effect coefficients (L.R, STG.MTG, species, and their two-way interactions L.R:STG.MTG and STG.MTG:species) were assigned flat priors over $(-\infty, +\infty)$. The population-level intercept was assigned a weakly informative Student-t prior ($\nu = 3$, $\mu = 12.5$, $\sigma = 2.5$), while the residual standard deviation (sigma) and the group-level standard deviations for the random intercept and random slopes (l.r.c and stg.mtg.c grouped by id) were assigned half-Student-t priors ($\nu = 3$, $\mu = 0$, $\sigma = 2.5$) bounded at 0). Correlations among the random effects within id were assigned a uniform Lewandowski–Kurowicka–Joe prior (LKJ, eta = 1).

In **Model 2**, population-level fixed-effect coefficients (species2, STG.MTG, and species2:STG.MTG) were likewise assigned flat priors. The population-level intercept was assigned a weakly informative Student-t prior ($\nu = 3$, $\mu = 0$, $\sigma = 2.5$), and the group-level standard deviation for the by-subject (id) random intercept was assigned a half-Student-t prior ($\nu = 3$, $\mu = 0$, $\sigma = 2.5$, bounded at 0). The model's precision parameter (phi) was assigned a weakly informative Gamma prior ($\alpha = 0.01$, $\beta = 0.01$).

**Table S2.**

| Parameter | Estimate | SD | 95% CrI | $\hat{R}$ | Bulk ESS | Tail ESS |
|---|---|---|---|---|---|---|
| Intercept (humans, left hemisphere, MTG) | **14.50** | 0.51 | **[13.51, 15.50]** | 1.00 | 1761 | 2833 |
| Hemisphere (right vs. left) | **-1.30** | 0.34 | **[-1.96, -0.65]** | 1.00 | 4408 | 5255 |
| Connection (STG vs. MTG) | **-1.92** | 0.52 | **[-2.92, -0.89]** | 1.00 | 2109 | 3179 |
| Species (bonobo vs. human) | **-1.73** | 0.84 | **[-3.40, -0.06]** | 1.00 | 1826 | 3387 |
| Species (chimpanzee vs. human) | **-5.04** | 0.89 | **[-6.79, -3.28]** | 1.00 | 1773 | 3207 |
| Species (gorilla vs. human) | **-5.41** | 0.73 | **[-6.85, -3.97]** | 1.00 | 1944 | 2834 |
| Species (orangutan vs. human) | **-4.42** | 0.87 | **[-6.11, -2.72]** | 1.00 | 2233 | 3521 |
| Hemisphere × connection | **1.15** | 0.39 | **[0.39, 1.93]** | 1.00 | 6029 | 5517 |
| Connection × species (bonobo) | **2.16** | 0.83 | **[0.53, 3.79]** | 1.00 | 2335 | 4253 |
| Connection × species (chimpanzee) | **5.07** | 0.86 | **[3.41, 6.78]** | 1.00 | 2046 | 3934 |
| Connection × species (gorilla) | **5.83** | 0.70 | **[4.42, 7.21]** | 1.00 | 2349 | 3438 |
| Connection × species (orangutan) | **5.34** | 0.86 | **[3.65, 7.01]** | 1.00 | 2650 | 3696 |

**Table S2. Posterior summary of the fixed effects of Model 1 (connectivity strength).** Estimates are posterior means on the log scale of the log-normal model, with posterior standard deviations (SD) and 95% credible intervals (CrI); estimates whose CrI excludes zero are shown in bold. The intercept represents the reference condition (humans, left hemisphere, MTG connection). Main effects of hemisphere and connection are contrasts within the reference group, and species effects are contrasts between each non-human great ape species and humans for the MTG connection. Hemisphere × connection tests whether the STG–MTG difference differs between hemispheres; connection × species terms test whether the STG–MTG difference in each species differs from that in humans. $\hat{R}$, potential scale reduction factor; ESS, bulk and tail effective sample sizes across 8,000 post-warm-up draws.

**Table S3.**

| Parameter | Estimate | SD | 95% CrI | $\hat{R}$ | Bulk ESS | Tail ESS |
|---|---|---|---|---|---|---|
| Intercept (other great apes, MTG) | **-1.05** | 0.31 | **[-1.68, -0.46]** | 1.00 | 4191 | 4994 |
| Group (humans vs. other great apes) | 0.10 | 0.54 | [-0.98, 1.17] | 1.00 | 4454 | 5448 |
| Connection (STG vs. MTG) | **0.98** | 0.31 | **[0.36, 1.58]** | 1.00 | 6660 | 6083 |
| Group × connection | -0.19 | 0.54 | [-1.24, 0.87] | 1.00 | 7400 | 6328 |

**Table S3. Posterior summary of the fixed effects of Model 2 (hemispheric asymmetry).** Estimates are posterior means on the logit scale of the Beta model of rescaled asymmetry quotients, with posterior standard deviations (SD) and 95% credible intervals (CrI); estimates whose CrI excludes zero are shown in bold. The intercept represents the reference condition (other great apes, MTG connection). Group is the contrast between humans and other great apes for the MTG tract, connection is the contrast between the STG and MTG connections in other great apes, and group × connection tests whether the group difference differs between connections. $\hat{R}$, potential scale reduction factor; ESS, bulk and tail effective sample sizes across 8,000 post-warm-up draws.

**Table S4.**

| **A. MTG/STG connectivity ratio per species** | | | |
|---|---|---|---|
| **Species** | **MTG:STG Ratio** | **95% CrI** | **Support (%)** |
| **Human** | **4.35 : 1 (4.35)** | **[1.52, 10.07]** | **99.7** |
| **Bonobo** | 0.56 : 1 (0.56) | [0.12, 1.67] | 88.8 |
| **Chimpanzee** | **1 : 31 (0.03)** | **[0.01, 0.10]** | **100.0** |
| **Gorilla** | **1 : 77 (0.01)** | **[0.00, 0.03]** | **100.0** |
| **Orangutan** | **1 : 42 (0.02)** | **[0.00, 0.07]** | **100.0** |
| **B. Pairwise comparison of MTG/STG ratios between species** | | | |
| **Contrast** | **Value** | **95% CrI** | **Support (%)** |
| Bonobo / Orangutan | **40.28** | **[3.59, 171.17]** | **99.9** |
| Bonobo / Gorilla | **55.60** | **[7.26, 203.87]** | **100.0** |
| Bonobo / Chimpanzee | **29.12** | **[2.47, 128.31]** | **99.6** |
| Human / Bonobo | **12.27** | **[1.76, 44.54]** | **99.6** |
| Orangutan / Gorilla | 2.36 | [0.27, 8.80] | 71.0 |
| Orangutan / Chimpanzee | 1.27 | [0.10, 5.35] | 61.9 |
| Human / Orangutan | **309.50** | **[38.22, 1,164.04]** | **100.0** |
| Chimpanzee / Gorilla | 3.40 | [0.36, 13.65] | 80.9 |
| Human / Gorilla | **435.84** | **[85.59, 1,373.73]** | **100.0** |
| Human / Chimpanzee | **228.55** | **[28.11, 865.65]** | **100.0** |
| **C. STG connection strength (difference of species means, $×10^3$)** | | | |
| **Contrast** | **Difference** | **95% CrI** | **Support (%)** |
| Bonobo - Chimpanzee | 249.6 | [-698.2, 1,404.8] | 71.9 |
| Bonobo - Gorilla | 22.0 | [-917.3, 1,197.5] | 51.2 |
| Bonobo - Human | 299.3 | [-374.7, 1,455.6] | 76.9 |

| | | | |
|---|---|---|---|
| Bonobo - Orangutan | -571.7 | [-2,802.0, 907.6] | 77.7 |
| Chimpanzee - Gorilla | -227.6 | [-1,176.3, 691.9] | 73.6 |
| Chimpanzee - Human | 49.7 | [-517.1, 884.6] | 51.3 |
| Chimpanzee - Orangutan | -821.3 | [-3,068.1, 405.9] | 89.9 |
| Gorilla - Human | 277.3 | [-321.5, 1,123.4] | 81.0 |
| Gorilla - Orangutan | -593.8 | [-2,788.6, 663.6] | 80.1 |
| Human - Orangutan | -871.1 | [-3,060.3, 151.7] | 93.9 |
| **D. MTG connection strength (difference of species means, $\times 10^3$)** | | | |
| **Contrast** | **Difference** | **95% CrI** | **Support (%)** |
| Bonobo - Chimpanzee | **378.7** | **[56.4, 1,190.0]** | **99.8** |
| Bonobo - Gorilla | **384.6** | **[64.4, 1,202.8]** | **100.0** |
| Bonobo - Human | **-1,626.4** | **[-4,600.4, -66.1]** | **97.9** |
| Bonobo - Orangutan | **366.0** | **[47.2, 1,189.5]** | **99.6** |
| Chimpanzee - Gorilla | 6.0 | [-14.8, 42.2] | 65.8 |
| Chimpanzee - Human | **-2,005.0** | **[-5,015.4, -618.9]** | **100.0** |
| Chimpanzee - Orangutan | -12.7 | [-78.3, 30.2] | 72.7 |
| Gorilla - Human | **-2,011.0** | **[-5,027.4, -626.6]** | **100.0** |
| Gorilla - Orangutan | -18.6 | [-81.3, 8.7] | 86.8 |
| Human - Orangutan | **1,992.4** | **[607.0, 5,006.3]** | **100.0** |

**Table S4. Species differences in STG and MTG connectivity (Model 1).** (A) Posterior estimates of the MTG/STG connectivity ratio per species; values above 1 indicate a stronger MTG than STG connection. (B) Pairwise comparisons of the MTG/STG ratio, expressed as the ratio of the two species’ ratios. (C, D) Pairwise differences in STG and MTG connection strength (normalized streamline counts, $\times 10^3$). Values are posterior means with 95% credible intervals (CrI). Support is the posterior support for the direction of the effect, that is, for a ratio above or below 1 (A, B) or for a positive or negative difference (C, D), as indicated by the estimate; values $\geq$ 95% indicate a credible effect and are shown in bold.

#### Robustness of the bonobo results

The intermediate position of bonobos did not depend on any single individual. In all four refits, the bonobo MTG/STG ratio remained higher than in chimpanzees, gorillas, and orangutans (posterior support $\geq$ 99.3%) and lower than in humans ($\geq$ 97.5%), and bonobo MTG connection strength remained higher than in the other non-human great apes ($\geq$ 98.3%). Only the difference in absolute MTG strength between humans and bonobos fell below our threshold when either adult female was excluded (93.5% and 94.6%); the corresponding difference in the MTG/STG ratio remained credible. STG connection strength did not differ between species in any refit.

**Table S5.**

| Contrast | Juvenile excluded | | | Male excluded | | | Adult female 1 excluded | | | Adult female 2 excluded | | |
|---|---|---|---|---|---|---|---|---|---|---|---|---|
| | **Mean** | **95% CrI** | **Support (%)** | **Mean** | **95% CrI** | **Support (%)** | **Mean** | **95% CrI** | **Support (%)** | **Mean** | **95% CrI** | **Support (%)** |
| **A. Pairwise comparison of MTG/STG connectivity ratio between species** | | | | | | | | | | | | |
| Bonobo / Orangutan | **42.92** | **[2.86, 196.21]** | **99.7** | **42.92** | **[2.84, 202.51]** | **99.8** | **36.18** | **[2.32, 168.41]** | **99.7** | **60.28** | **[4.11, 284.62]** | **99.9** |
| Bonobo / Gorilla | **59.04** | **[5.43, 243.42]** | **100.0** | **60.03** | **[5.60, 251.45]** | **100.0** | **52.15** | **[4.85, 226.71]** | **99.9** | **84.91** | **[8.42, 348.04]** | **100.0** |
| Bonobo / Chimpanzee | **31.31** | **[1.98, 146.20]** | **99.5** | **31.68** | **[2.03, 145.54]** | **99.5** | **26.38** | **[1.86, 121.03]** | **99.3** | **44.92** | **[3.29, 205.75]** | **99.8** |
| Human / Bonobo | **14.29** | **[1.50, 56.40]** | **98.9** | **14.15** | **[1.48, 55.20]** | **99.0** | **16.70** | **[1.56, 70.91]** | **99.0** | **9.46** | **[0.99, 36.44]** | **97.5** |
| Orangutan / Gorilla | 2.38 | [0.28, 8.98] | 71.0 | 2.38 | [0.27, 9.00] | 70.4 | 2.52 | [0.28, 9.92] | 71.4 | 2.34 | [0.28, 8.88] | 71.4 |
| Orangutan / Chimpanzee | 1.27 | [0.10, 5.86] | 61.6 | 1.30 | [0.10, 5.64] | 62.3 | 1.33 | [0.10, 5.87] | 60.9 | 1.32 | [0.10, 5.84] | 60.7 |
| Human / Orangutan | **309.65** | **[40.21, 1,118.31]** | **100.0** | **313.68** | **[38.87, 1,135.71]** | **100.0** | **305.48** | **[36.19, 1,198.32]** | **100.0** | **302.47** | **[37.66, 1,099.82]** | **100.0** |
| Chimpanzee / Gorilla | 3.35 | [0.34, 13.45] | 79.9 | 3.32 | [0.35, 13.73] | 80.7 | 3.40 | [0.36, 14.25] | 79.8 | 3.23 | [0.35, 12.89] | 79.8 |
| Human / Gorilla | **438.32** | **[81.71, 1,411.03]** | **100.0** | **444.33** | **[84.34, 1,410.27]** | **100.0** | **440.83** | **[80.81, 1,436.20]** | **100.0** | **430.02** | **[84.59, 1,288.04]** | **100.0** |
| Human / Chimpanzee | **237.73** | **[28.72, 916.05]** | **100.0** | **239.98** | **[28.21, 874.96]** | **100.0** | **232.62** | **[26.38, 874.36]** | **100.0** | **231.57** | **[27.51, 886.01]** | **100.0** |
| **B. STG connection strength (difference of species means, $\times 10^3$)** | | | | | | | | | | | | |
| Bonobo - Chimpanzee | 55.1 | [-851.5, 1,119.5] | 53.9 | 278.0 | [-828.5, 1,717.5] | 69.7 | 583.8 | [-529.8, 2,405.1] | 83.0 | 303.2 | [-754.8, 1,870.0] | 70.4 |
| Bonobo - Gorilla | -188.0 | [-1,102.0, 888.6] | 72.0 | 68.2 | [-970.0, 1,535.5] | 50.0 | 396.6 | [-752.9, 2,200.6] | 70.7 | 90.1 | [-958.8, 1,628.3] | 51.5 |
| Bonobo - Human | 90.9 | [-572.2, 1,139.1] | 54.3 | 341.8 | [-450.5, 1,760.2] | 74.3 | 650.6 | [-285.5, 2,460.8] | 88.1 | 366.4 | [-432.0, 1,896.8] | 75.4 |
| Bonobo - Orangutan | -768.5 | [-2,828.7, 557.3] | 88.2 | -545.0 | [-2,875.5, 1,130.7] | 75.2 | -167.0 | [-2,262.6, 1,830.7] | 58.7 | -504.3 | [-2,760.2, 1,216.7] | 74.2 |
| Chimpanzee - Gorilla | -243.1 | [-1,170.0, 655.9] | 75.9 | -209.8 | [-1,154.9, 817.5] | 72.5 | -187.2 | [-1,124.6, 771.6] | 70.6 | -213.2 | [-1,152.0, 741.8] | 72.3 |
| Chimpanzee - Human | 35.8 | [-571.9, 879.7] | 50.3 | 63.8 | [-563.4, 994.2] | 52.5 | 66.9 | [-538.8, 903.6] | 54.6 | 63.1 | [-565.2, 924.0] | 53.0 |
| Chimpanzee - Orangutan | -823.6 | [-2,872.9, 368.9] | 90.8 | -823.0 | [-3,066.5, 502.6] | 88.6 | -750.8 | [-2,747.9, 491.2] | 88.7 | -807.5 | [-3,008.6, 466.3] | 88.7 |
| Gorilla - Human | 278.9 | [-335.0, 1,136.8] | 81.3 | 273.6 | [-365.1, 1,135.2] | 80.3 | 254.1 | [-327.4, 1,071.1] | 79.9 | 276.3 | [-349.5, 1,146.9] | 80.2 |
| Gorilla - Orangutan | -580.5 | [-2,579.1, 611.4] | 80.7 | -613.2 | [-2,832.0, 640.0] | 78.9 | -563.5 | [-2,467.8, 588.7] | 81.1 | -594.4 | [-2,780.4, 672.7] | 79.6 |
| Human - Orangutan | -859.4 | [-2,877.1, 141.9] | 94.4 | -886.8 | [-3,033.3, 189.3] | 93.2 | -817.6 | [-2,744.9, 147.7] | 93.7 | -870.7 | [-3,048.5, 164.8] | 93.5 |
| **C. MTG connection strength (difference of species means, $\times 10^3$)** | | | | | | | | | | | | |
| Bonobo - Chimpanzee | **281.5** | **[25.6, 1,042.1]** | **99.5** | **414.3** | **[40.0, 1,527.5]** | **99.7** | **489.4** | **[49.1, 1,847.4]** | **99.8** | **600.8** | **[73.7, 2,083.6]** | **99.9** |
| Bonobo - Gorilla | **287.1** | **[32.2, 1,051.7]** | **99.9** | **421.0** | **[48.9, 1,526.6]** | **99.9** | **496.3** | **[58.6, 1,853.5]** | **99.9** | **606.8** | **[79.8, 2,082.9]** | **100.0** |
| Bonobo - Human | **-1,743.2** | **[-4,591.5, -218.1]** | **98.8** | **-1,637.4** | **[-4,566.6, 150.4]** | **96.7** | -1,474.2 | [-4,451.5, 443.6] | 94.6 | -1,383.9 | [-4,184.7, 618.8] | 93.5 |
| Bonobo - Orangutan | **268.7** | **[9.4, 1,039.6]** | **98.3** | **401.8** | **[22.6, 1,511.8]** | **99.0** | **477.4** | **[35.5, 1,838.3]** | **99.3** | **587.8** | **[60.7, 2,060.1]** | **99.6** |
| Chimpanzee - Gorilla | 5.6 | [-14.8, 39.8] | 64.5 | 6.6 | [-14.9, 47.0] | 65.8 | 6.9 | [-14.8, 46.8] | 67.5 | 6.0 | [-14.2, 43.8] | 65.1 |
| Chimpanzee - Human | **-2,024.7** | **[-4,908.0, -645.4]** | **100.0** | **-2,051.7** | **[-4,997.4, -599.6]** | **100.0** | **-1,963.6** | **[-4,886.2, -574.4]** | **100.0** | **-1,984.6** | **[-4,734.7, -619.6]** | **100.0** |
| Chimpanzee - Orangutan | -12.8 | [-74.2, 28.5] | 73.3 | -12.5 | [-80.8, 34.7] | 71.7 | -12.1 | [-79.0, 34.4] | 70.9 | -13.0 | [-81.3, 32.2] | 72.9 |
| Gorilla - Human | **-2,030.3** | **[-4,899.5, -655.5]** | **100.0** | **-2,058.4** | **[-5,011.0, -610.5]** | **100.0** | **-1,970.5** | **[-4,902.0, -583.1]** | **100.0** | **-1,990.7** | **[-4,740.1, -623.8]** | **100.0** |
| Gorilla - Orangutan | -18.4 | [-79.2, 9.3] | 86.7 | -19.1 | [-83.3, 9.7] | 86.6 | -19.0 | [-84.0, 8.8] | 86.8 | -19.0 | [-85.3, 9.3] | 86.9 |
| Human - Orangutan | **2,011.9** | **[639.8, 4,884.0]** | **100.0** | **2,039.2** | **[593.8, 4,973.9]** | **100.0** | **1,951.5** | **[564.7, 4,865.0]** | **100.0** | **1,971.7** | **[607.5, 4,720.2]** | **100.0** |

**Table S5. Leave-one-out sensitivity analysis for the bonobo sample.** Species contrasts for the MTG/STG connectivity ratio (A) and for absolute STG (B) and MTG (C) connection strength, recomputed after excluding each bonobo in turn (the juvenile, the male, and each of the two adult females). Values are posterior means with 95% credible intervals (CrI). Support is the posterior support for the direction of the effect, that is, for a ratio above or below 1 (A) or for a positive or negative difference (B, C), as indicated by the estimate; values $\geq 95\%$ indicate a credible effect and are shown in bold. Connection strengths are normalized streamline counts. All four refits converged ($\hat{R} \leq 1.01$ for all parameters), with posterior predictive checks comparable to those of the full mode.

### Asymmetry of the STG and MTG connections

**Table S6.**

**A. Group estimates of Asymmetry Quotient (AQ)**

| **Group** | **n** | **STG connection** | | **MTG connection** | |
|---|---|---|---|---|---|
| | | **Mean AQ** | **95% CrI** | **Mean AQ** | **95% CrI** |
| **Humans** | 8 | -0.15 | [-0.99, 0.70] | **-0.85** | **[-1.48, -0.06]** |
| **Other great apes** | 17 | -0.07 | [-0.66, 0.55] | **-0.94** | **[-1.37, -0.43]** |

**B. Group difference of Asymmetry Quotient (AQ)**

| **Connection (humans - other great apes)** | **Δ AQ** | **95% CrI** | **Support (%)** |
|---|---|---|---|
| **STG** | -0.09 | [-1.13, 0.97] | 56.7 |
| **MTG** | 0.09 | [-0.71, 0.99] | 56.8 |

**Table S6. Hemispheric asymmetry of the STG and MTG connections in humans and other great apes (Model 2).** Asymmetry quotients, $AQ=2\times(R-L)/(R+L)$, estimated with a Beta regression including group (humans, other great apes), connection, and their interaction as fixed effects and a random intercept for each individual. Negative values indicate leftward and positive values rightward asymmetry. Two specimens with a lesioned hemisphere were excluded (table S1). (A) Posterior mean AQ per group with 95% credible intervals (CrI); estimates whose CrI excludes zero are shown in bold. (B) Difference between humans and other great apes; positive values indicate weaker leftward asymmetry in humans. Support is the posterior support for the direction of the effect.

#### Species-level lateralization

Species-level estimates indicated no credible STG asymmetry in any species (all 95% CrI including 0). For the MTG connection, we found strong statistical support for a left lateralization in humans, chimpanzees and bonobos but not in orangutan and gorillas with 95% CrIs overlapping 0 (table S7). Two factors suggest caution. First, in several chimpanzees the right-hemisphere MTG connection was very weak, which drives AQ values toward their limit of -2 independently of the absolute connection strength. Second, all four chimpanzees were zoo-housed, a group in which leftward MTG asymmetry was previously found to be more frequent than in wild individuals (*18*). The leftward MTG asymmetry of the pooled non-human great apes is therefore driven mainly by the two *Pan* species.

**Table S7.**

| Species | n | STG connection | | MTG connection | |
|---|---|---|---|---|---|
| | | **Mean AQ** | **95% CrI** | **Mean AQ** | **95% CrI** |
| **Human** | 8 | -0.16 | [-0.94, 0.66] | **-0.85** | **[-1.45, -0.08]** |
| **Bonobo** | 3 | -0.45 | [-1.49, 0.84] | **-1.21** | **[-1.84, -0.12]** |
| **Chimpanzee** | 4 | -0.56 | [-1.48, 0.57] | **-1.61** | **[-1.92, -1.01]** |
| **Gorilla** | 7 | 0.19 | [-0.70, 1.06] | -0.38 | [-1.13, 0.46] |
| **Orangutan** | 3 | 0.39 | [-0.97, 1.54] | -0.51 | [-1.52, 0.74] |

**Table S7. Species-level hemispheric asymmetry of the STG and MTG connections (exploratory analysis; Model 2b).** Asymmetry quotients, $AQ=2\times(R-L)/(R+L)$, estimated with a Beta regression including species, connection, and their interaction as fixed effects and a random intercept for each individual. Negative values indicate leftward and positive values rightward asymmetry. Two specimens with a lesioned hemisphere were excluded (table S1). Posterior mean AQ per species with 95% credible intervals (CrI); estimates whose CrI excludes zero are shown in bold.

### Individual connectivity values and asymmetry quotients

**Data S1. Individual connectivity values and asymmetry quotients.** Normalized connectivity (number of streamlines reaching the frontal and the respective temporal waypoint mask, divided by the number of seed voxels and multiplied by 1000) of the arcuate fasciculus connections with the middle temporal gyrus (MTG) and the superior temporal gyrus (STG) in the left and right hemispheres, rounded to the nearest 100. Asymmetry quotients were computed from unrounded values as $AQ=2\times(R-L)/(R+L)$; negative values indicate leftward and positive values rightward asymmetry.

| Species | Subject | Left MTG | Right MTG | Left STG | Right STG | AQ MTG | AQ STG |
|---|---|---:|---:|---:|---:|---:|---:|
| **Bonobo** | Bonobo 1 | 498,400 | 63,400 | 1,108,200 | 111,500 | -1.548 | -1.6344 |
| | Bonobo 2[a] | 119,500 | 143,100 | 167,000 | 162,800 | excl.[a] | excl.[a] |
| | Bonobo 3 | 938,500 | 471,600 | 1,118,800 | 1,369,400 | -0.662 | 0.2014 |
| | Bonobo 4 | 252,600 | 16,700 | 333,500 | 410,800 | -1.752 | 0.2077 |
| **Chimpanzee** | Chimpanzee 1 | 8,200 | 2,500 | 218,500 | 264,400 | -1.066 | 0.1898 |
| | Chimpanzee 2 | 139,800 | 1,600 | 1,074,700 | 238,700 | -1.955 | -1.2729 |
| | Chimpanzee 3 | 25,200 | 200 | 97,400 | 13,000 | -1.973 | -1.5283 |
| | Chimpanzee 4 | 48,500 | 1,100 | 634,800 | 843,900 | -1.912 | 0.2828 |
| **Gorilla** | Gorilla 1 | 1,900 | 200 | 256,300 | 364,000 | -1.654 | 0.3470 |
| | Gorilla 2 | 15,400 | 3,200 | 752,600 | 415,100 | -1.314 | -0.5781 |
| | Gorilla 3 | 14,500 | 600 | 269,100 | 207,100 | -1.837 | -0.2606 |
| | Gorilla 4 | 700 | 600 | 598,100 | 138,300 | -0.068 | -1.2486 |
| | Gorilla 5 | 153,800 | 32,800 | 604,500 | 1,537,500 | -1.297 | 0.8711 |
| | Gorilla 6 | 100 | 45,500 | 263,800 | 1,934,000 | 1.992 | 1.5200 |
| | Gorilla 7 | 58,300 | 79,600 | 343,200 | 558,800 | 0.309 | 0.4781 |
| **Orangutan** | Orangutan 1 | 500 | 700 | 364,200 | 875,700 | 0.392 | 0.8252 |
| | Orangutan 2 | 168,500 | 1,600 | 933,300 | 1,462,000 | -1.962 | 0.4414 |
| | Orangutan 3 | 76,200 | 290,600 | 506,000 | 498,800 | 1.169 | -0.0143 |
| | Orangutan 4[b] | 43,200 | | 842,000 | | excl.[b] | excl.[b] |
| **Human** | Human 1 | 1,022,100 | 398,000 | 272,600 | 184,900 | -0.879 | -0.384 |
| | Human 2 | 2,158,100 | 323,800 | 332,000 | 250,700 | -1.478 | -0.279 |
| | Human 3 | 1,876,300 | 666,600 | 476,500 | 411,600 | -0.951 | -0.146 |
| | Human 4 | 1,723,200 | 737,500 | 271,600 | 212,600 | -0.801 | -0.244 |
| | Human 5 | 2,030,400 | 717,600 | 235,700 | 431,400 | -0.955 | 0.587 |
| | Human 6 | 1,719,300 | 436,800 | 252,700 | 180,500 | -1.190 | -0.333 |
| | Human 7 | 2,948,200 | 1,320,300 | 393,400 | 605,800 | -0.763 | 0.425 |
| | Human 8 | 1,386,500 | 643,500 | 236,200 | 74,100 | -0.732 | -1.044 |

[a] Small lesion (< 1 cm) in the left middle MTG that occurred after brain extraction and truncated the MTG tract; values were retained in Model 1, but the specimen was excluded from the lateralization analysis (Models 2 and 2b). [b] Lesion of the right hemisphere that precluded tractography; right-hemisphere values (grey) were not analyzed, and the specimen was excluded from the lateralization analysis (Models 2 and 2b).

<u>Model diagnostics</u>

**Fig S5.**

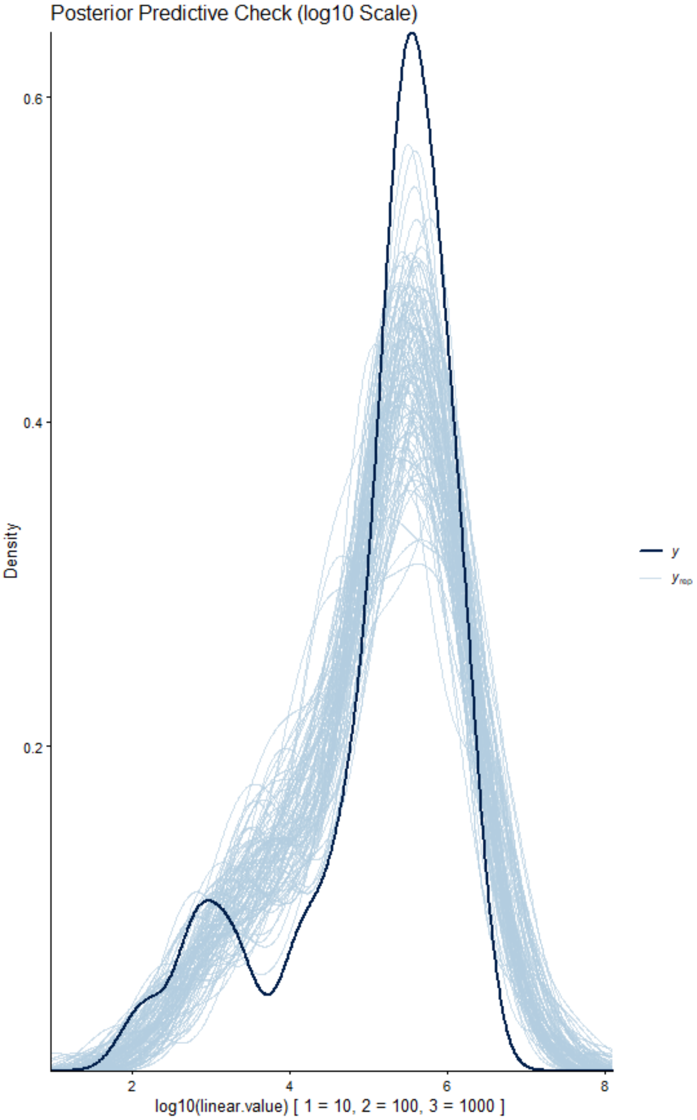


**Fig. S5. Posterior predictive check for Model 1.** Density of the observed connectivity values ($y$, dark line) and of 100 datasets simulated from the posterior predictive distribution (*y*rep, light lines), shown on a log10 scale. The simulated data reproduce the location and range of the observed values.

**Fig S6.**

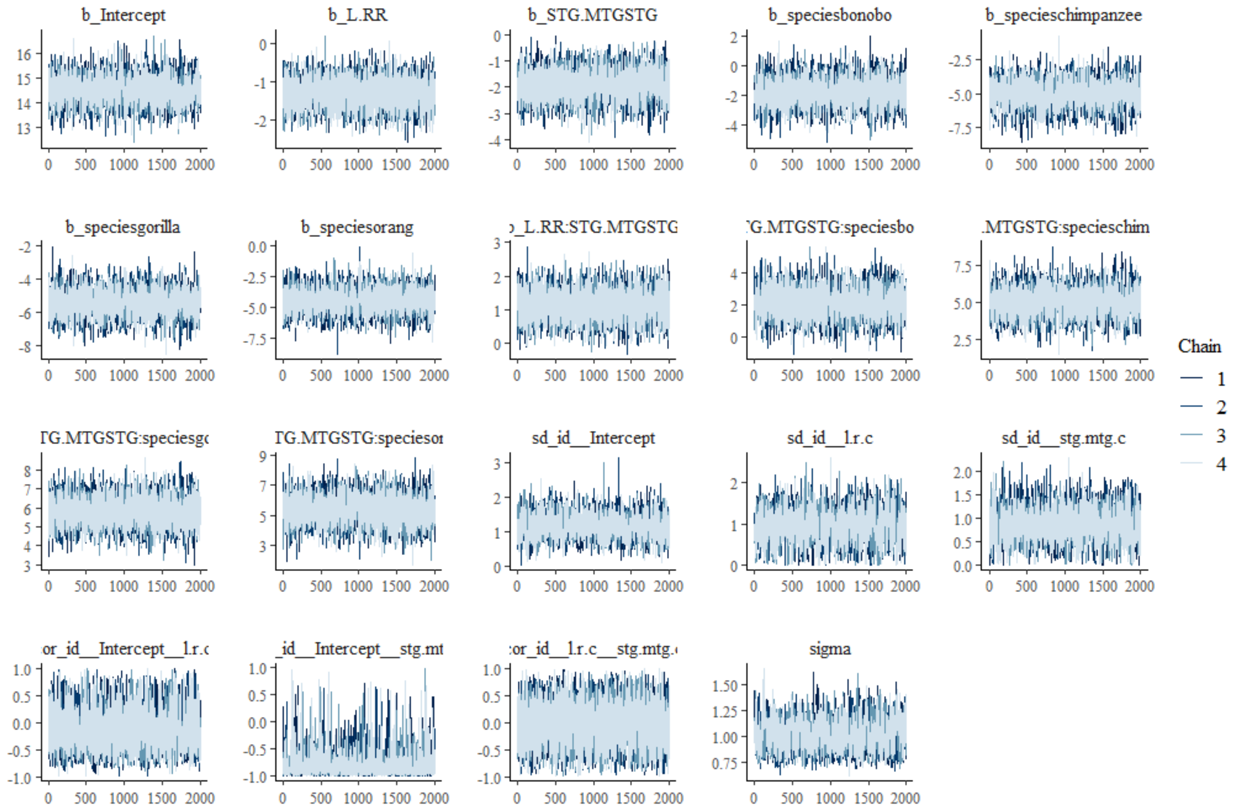


**Fig. S6. Convergence diagnostics for Model 1.** Trace plots of the four MCMC chains for all fixed effects, random-effect standard deviations and correlations, and the residual standard deviation ($\sigma$), showing stationary and well-mixed chains. $\hat{R}$ values and effective sample sizes are reported in table S2.

**Fig S7.**

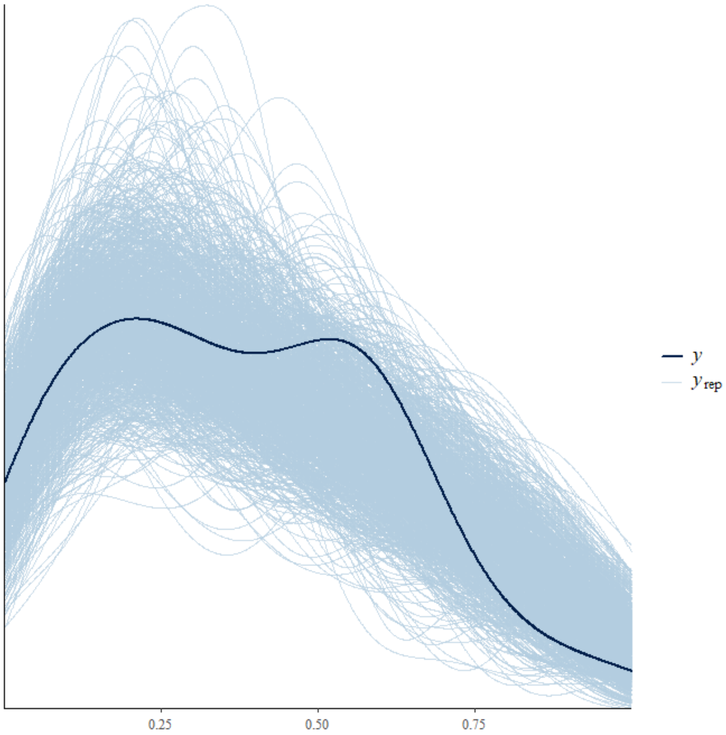


**Fig. S7. Posterior predictive check for Model 2.** Density of the observed asymmetry quotients rescaled to the unit interval (AQ_beta; *y*, dark line) and of 100 datasets simulated from the posterior predictive distribution (*y*rep, light lines).

**Fig S8.**

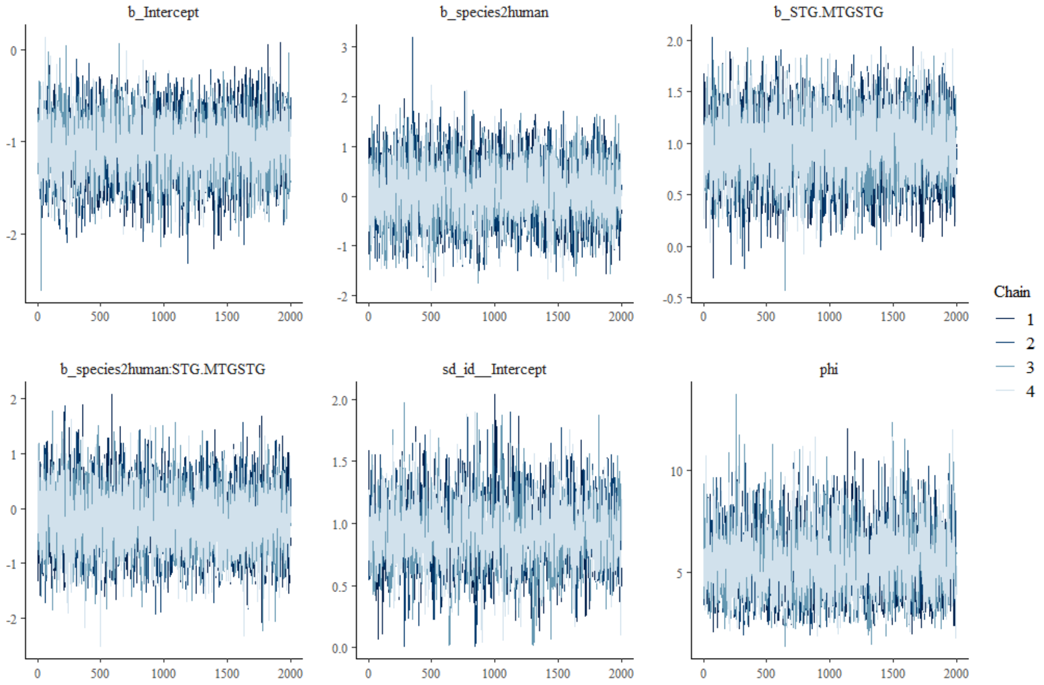


**Fig. S8. Convergence diagnostics for Model 2.** Trace plots of the four MCMC chains for all fixed effects, the random-intercept standard deviation, and the precision parameter ($\varphi$). $\hat{R}$ values and effective sample sizes are reported in table S3.
